# Tissue mechanics shapes and times species-specific blastocyst morphogenesis

**DOI:** 10.64898/2026.12.12.773217

**Authors:** Theresa Maria Sommer, Nicolas Ecker, Maria Tryfonos, Naoya Hino, Marius Regin, Kate E. Cavanaugh, Ronan Quenec’Hdu, Panagiotis Stamatiadis, Jana Slováková, Alexandre Bruneau, Heidar Heidari Khoei, Emiel van Genderen, Yvonne Scholte op Reimer, Jinwoo Seong, Laurent David, Edouard Hannezo, Diana Pinheiro, Orion D. Weiner, Carl-Philipp Heisenberg, Hilde Van de Velde, Hervé Turlier, Nicolas Rivron

**Affiliations:** Institute of Molecular Biotechnology of the Austrian Academy of Sciences (IMBA), Vienna BioCenter (VBC), Vienna, Austria; Center for Interdisciplinary Research in Biology (CIRB), Collège de France, CNRS, INSERM, Université PSL, 11, place Marcelin Berthelot, Paris 75005, France; Department of Genetics, Reproduction and Development (GRAD), Vrije Universiteit Brussel, Brussel, Belgium; Institute of Science and Technology Austria, Klosterneuburg, Austria; Department of Gastroenterology, Infectious Diseases and Rheumatology, BIH Center for Regenerative Therapies, Charité Universitätsmedizin Berlin, Corporate Member of Freie Universität Berlin and Humboldt-Universität zu Berlin and the Berlin Institute of Health (BIH), Berlin, Germany; Berlin Institute of Health at Charité - Universitätsmedizin Berlin, BIH Biomedical Innovation Academy, BIH Charité Junior Clinician Scientist Program, Berlin, Germany; Department of Biochemistry and Biophysics, University of California, San Francisco, San Francisco, CA, USA; Cardiovascular Research Institute, University of California, San Francisco, San Francisco, CA, USA; Brussels IVF, Universitair Ziekenhuis Brussel, Brussel, Belgium; Nantes Université, CHU Nantes, Inserm, CR2TI, Nantes, France; Nantes Université, CHU Nantes, CNRS, Inserm, BioCore, Nantes, France; CHU Nantes, Service de Médecine et Biologie de la Reproduction, Nantes, France; Institute of Molecular Pathology (IMP), Vienna BioCenter (VBC), Vienna, Austria; Center for Integrative Biology (CBI), University of Toulouse, CNRS, Toulouse, France

**Author notes:** Equal contribution (Theresa Maria Sommer, Nicolas Ecker).

## Abstract

In developing embryos, species differences often manifest in distinct tissue shapes and timing of morphogenesis. Human and mouse blastocysts share a conserved architecture, yet their inner cell mass and trophectoderm tissues adopt distinct geometries. The polar trophectoderm, which forms the placental stem-cell compartment in both species, initiates its morphogenesis before implantation in humans but only after implantation in mice. The mechanisms underlying distinct blastocyst shapes and onsets of polar trophectoderm morphogenesis remain unclear. Here, by combining morphometry of human and mouse blastocysts with stem cell models, biophysical measurements, perturbations of actomyosin contractility and three-dimensional physical modelling, we show that species-specific blastocyst shapes are established from the onset of blastulation and reflect distinct tissue mechanics: an asymmetry of surface tensions between the polar and mural trophectoderm that is inverted between species, together with a more contractile inner cell mass in humans. Physical modelling shows that these mechanical differences suffice to generate the species-specific blastocyst shapes, which perturbations show to require actomyosin contractility. Polar trophectoderm morphogenesis is driven by increased apical tension in both species: in mice, it follows the release of mural tension upon implantation^1,2^, whereas the polar-dominant tension of the human trophectoderm can account for its pre-implantation onset. Together, these findings reveal a mechanical basis for species differences in the shape and timing of early mammalian development.

## Introduction

Placental mammals share a globally conserved organisation of their preimplantation embryo, the blastocyst, an epithelial cyst formed of trophectoderm cells (TE, future placenta), enclosing a fluid-filled cavity (blastocoel) and an asymmetrically positioned inner cell mass tissue (ICM, future foetus and yolk sac)^3–7^ (Fig. 1a). This asymmetry creates a spatial and functional separation between the mural TE (mTE), facing only the blastocoel cavity, and the polar TE (pTE), which directly interfaces with the ICM^1^. The polar region acts as an essential organising centre^8–10^: it supports development of the ICM into the foetus^11,12^ and of the pTE epithelium into a multilayered trophoblast stem-cell reservoir^10,13–15^ that forms the foetal part of the placenta^10,9,13^.

**Figure 1.**
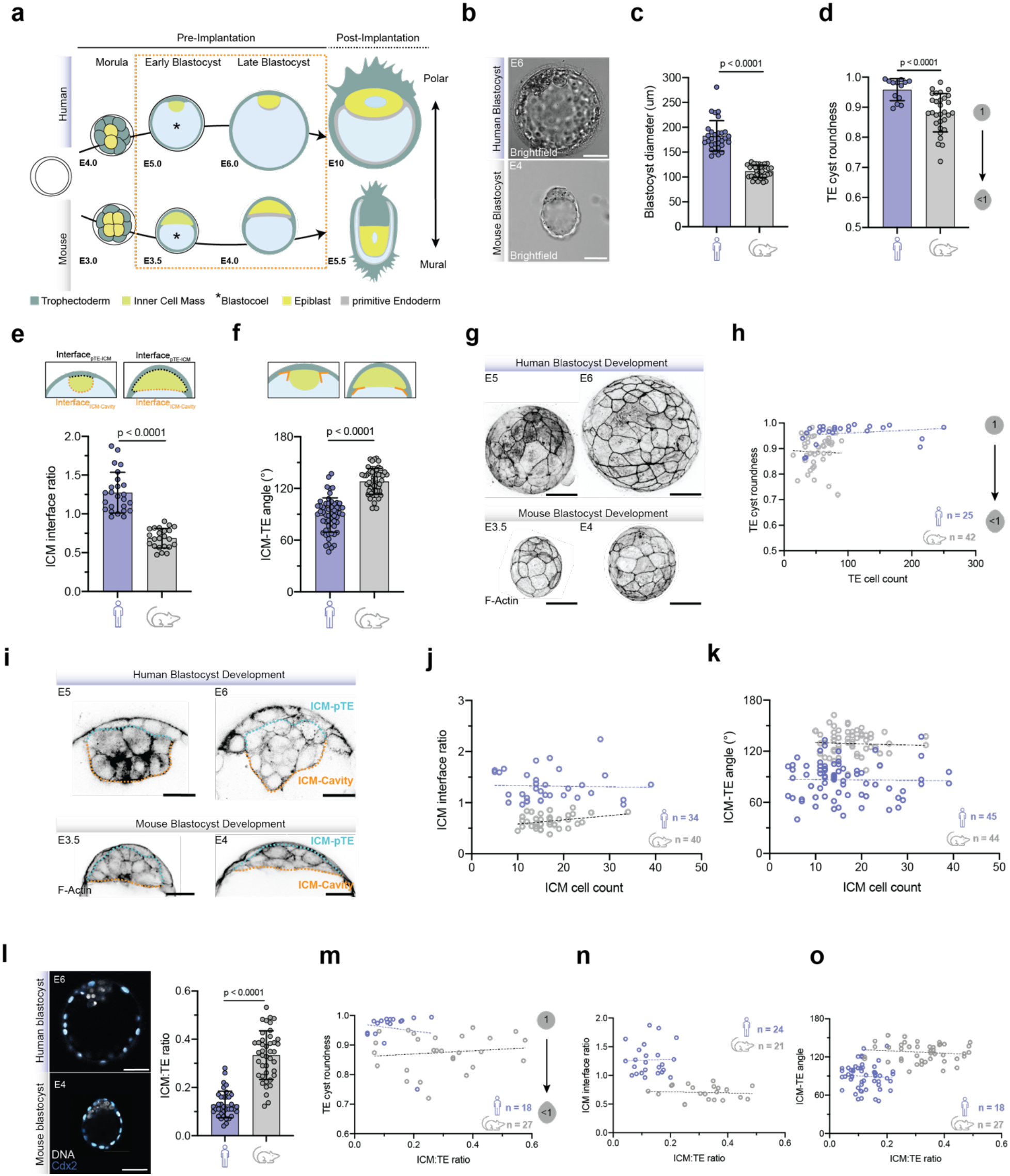
Developmentally aligned human and mouse blastocysts display distinct TE cyst and ICM tissue shapes, independently of cell number and lineage composition. a) Embryonic development of humans (top) and mice (bottom) from pre-implantation stages, starting from the single-cell embryo to post-implantation stages depicting the embryos with a pro-amniotic cavity, shortly before gastrulation. The orange box highlights human and mouse blastocyst development and the arrow on the right indicates the orientation of the embryos along the polar-mural axis. *blastocoel cavity, E: embryonic day/days post fertilisation. b) Brightfield images of developmentally aligned E6 human and E4 mouse blastocysts. Scale bars = 50um. c) Blastocyst diameter (um) of human E6 (n = 30 embryos) and E4 mouse blastocysts (n = 35 embryos). d) TE cyst roundness of E6 human (n = 13 embryos) and E4 mouse TE cysts (n = 30 embryos). Schematic representation of a spherical TE cyst (roundness = 1) and asymmetric TE cyst (roundness <1) e) Schematic representation of the ICM interface ratio that describes the length of the interface_ICM-Cavity_ (orange) divided by the length of interface_pTE-ICM_ (black), top. ICM interface ratio measurements of E6 human (n = 26 embryos) and E4 mouse blastocysts (n = 23 embryos), bottom. f) Schematics of ICM-TE angles (orange) in blastocysts of both species, top. ICM-TE angle measurements of E6 human blastocysts (n = 57 contacts of 30 embryos) and E4 mouse blastocysts (n = 57 contacts of 31 embryos), bottom. g) Maximum intensity projections of early (E5) and mid-stage (E6) human blastocysts (top) that are developmentally aligned to early (E3.5) and mid-stage (E4) mouse blastocysts (bottom) stained for F-Actin (black). Scale bars = 50 um. h) Correlation of TE cell number with the TE cyst roundness of developing blastocysts. Pearson correlations R = 0.2004 for human (n = 25 embryos, P = 0.3369), - 0.03585 for mouse (n = 44 embryos, P = 0.8173). i) Immunofluorescence images of the equatorial plane of the polar region (pTE and ICM) of early (E5) and mid-stage (E6) human blastocysts (top) that are developmentally aligned to early (E3.5) and mid-stage (E4) mouse blastocysts (bottom) stained for F-Actin (black). Scale bars = 25um. The ICM interfaces are outlined (pTE-ICM in turquoise; ICM-Cavity in orange). j) ICM interface ratios as a function of ICM cell number of developing human blastocysts (E5 to E6) and mouse blastocysts (E3.5 to E4). Pearson correlations R = - 0.02888 for human (n = 34 embryos, P = 0.8712), 0.3105 for mouse (n = 40 embryos, P = 0.0512). k) ICM-TE angle as a function of ICM cell number of developing human blastocysts (E5 to E6) and mouse blastocysts (E3.5 to E4). Pearson correlations R = -0.01937 for human (73 contacts of 45 embryos, P = 0.8712), -0.08625 for mouse (85 contacts of 44 blastocysts, P = 0.4325). l) Immunofluorescence staining of E6 human blastocyst for GATA3 (TE, blue), Hoechst marking DNA (grey) and E4 mouse blastocyst for CDX2 (TE, blue), Hoechst marking DNA (grey), left. Scale bars = 50um. Ratio of ICM to TE cells (ICM:TE ratio) of E6 human and E4 mouse blastocysts (n = 37 human embryos and n = 42 mouse embryos), right. m) TE cyst roundness of human blastocysts and mouse blastocysts as a function of their ICM:TE ratios. Pearson correlations R = -0.1343 for human (n = 18 embryos, P = 0.5952), 0.1280 for mouse (n = 27 embryos, P = 0.5248). n) ICM interface ratio of human blastocysts and mouse blastocysts as a function of their ICM:TE ratio. Pearson correlations R = 0.02980 for human (n = 24 embryos, P = 0.8901), -0.07715 for mouse (n = 21 embryos, P = 0.7396). o) ICM–TE angle of human blastocysts and mouse blastocysts as a function of their ICM:TE ratio. Pearson correlations R = -0.04959 for human blastocysts (56 contacts of 28 human blastocysts, P = 0.7218), -0.08625 for mouse blastocysts (85 contacts of 44 mouse blastocysts, P = 0.4325). Human, blue; mouse, grey. Bars, mean ± s.d.; dashed lines, P values, Welch’s t-test (c,d,e,f,l), correlations, two-tailed Pearson test (h,j,k,m,n,o).

Despite a globally conserved architecture, blastocyst cell numbers, lineage ratios and sizes differ across species^16–18^. Qualitative differences in tissue shapes have been reported particularly between humans and mice^17,19^. Furthermore, the two species differ in their implantation sites as humans implant via the pTE^20^, whereas mice implant via the opposite mTE^10^, yet both establish the trophoblast stem-cell reservoir on their polar sides^10,13,21^. The relative timing of this morphogenetic event differs as it is initiated before implantation in humans^21,22^, but after implantation in mice^10,12,13,15,23,1,24,2^. The origins and mechanisms of species differences in blastocyst shapes and relative timing (heterochrony)^25^ of pTE morphogenesis remain elusive. Cell and tissue shapes, as well as morphogenetic processes, largely result from the balance of cell and tissue surface tensions^26,27^. While the mechanics of the mouse blastocyst have been studied^1,2,12,24,28,29^, the tissue mechanics of the human blastocyst remains uncharacterised. We therefore asked whether mechanical differences underlie the divergent developmental trajectories of human and mouse blastocysts.

Here, using human and mouse blastocysts, human stem-cell-based embryo models (blastoids)^30,31^, biophysical measurements and three-dimensional physical modelling, we show that embryo morphologies are species-specific from the onset of blastulation, reflecting distinct mechanical properties of the ICM and TE tissues. We identify an inversion of TE surface tensions along the polar–mural axis between species which, together with a more contractile ICM in humans, generate species-specific blastocyst shapes. We further show that pTE morphogenesis is initiated by increased apical contractility in both species, and that the polar-dominant TE tension of human blastocysts can account for its earlier onset before implantation. Together, these findings reveal a mechanical basis for species-specific blastocyst shapes and heterochronic pTE morphogenesis, suggesting that tissue mechanics may contribute to evolutionary divergence in early mammalian development.

## Results

First, we quantitatively compared blastocyst tissue morphologies after cell types were fully specified (TE, ICM = epiblast and primitive endoderm/hypoblast) but prior to human pTE morphogenesis^21,22^, corresponding to embryonic day 6 (E6) in humans^14^ and embryonic day 4 (E4) in mice^32^ (Fig. 1a, b). High-quality human blastocysts (see Methods) formed larger, nearly spherical TE cysts (diameter = 182.8 ± 30.5 µm; cyst roundness = 0.952 ± 0.054) with symmetric polar and mural pole curvatures (Fig. 1c-d; Extended Data Fig. 1a,b; see Methods), whereas mouse blastocysts formed smaller, oval TE cysts (diameter = 111.6 ± 12.6 µm and cyst roundness 0.881 ± 0.063) with a more sharply curved polar pole (Fig. 1c, d; Extended Data Fig. 1a, b).

The ICM geometries also differed, as the interface_ICM-cavity_ was convex in humans, but flat-to-concave in mice (Extended Data Fig. 1c). Accordingly, the ICM interface ratio (interface_ICM–cavity_/interface_ICM–pTE_) was higher in humans (1.27 ± 0.26), describing a dome-shaped ICM, than in mice (0.68 ± 0.12), describing a crescent-shaped ICM (Fig. 1e); the enclosed ICM-TE contact angles were correspondingly narrower in humans (86.76° ± 19.95°) than in mice (122.20° ± 21.45°) (Fig. 1f).

To determine whether distinct tissue morphologies emerged progressively or reflected intrinsic species identity, we extended the analysis to earlier blastocysts (human E5 and mouse E3.5, Fig. 1a). By using the lineage specific cell count as proxy for developmental stage, we measured that species-specific tissue morphologies were independent of the stage (Fig. 1g-k). Morphokinetic analysis of individual embryos confirmed that, as soon as the blastocoel had formed, human embryos displayed a nearly spherical TE cyst and a dome-shaped ICM that were preserved throughout pre-implantation development (Extended Data Fig. 1d–g), while mouse embryos maintained an oval TE cyst and crescent ICM (Extended Data Fig. 1h–k). Together, these data show that human and mouse blastocyst morphologies are species-specific from the onset of blastulation.

We reasoned that the morphological differences could arise non-cell-autonomously as blastocysts of different species obtain distinct cellular proportions^16,18^. Human blastocysts had a higher total cell number and allocated more cells to the TE, resulting in a smaller ICM:TE ratio compared to mice (Fig. 1l; Extended Data Fig. 2a,b), which, because cell numbers scaled with tissue size, translated into species-specific tissue volume ratios (Extended Data Fig. 2d-f). Nonetheless, when relating the lineage cell counts or lineage ratios to tissue metrics, no significant relationship was observed in either species (Fig. 1h,j,k,m–o). To challenge this observation, we turned to human blastoids, a stem cell-based blastocyst model^30,31,33^ that recapitulated the morphology of E6 human blastocysts (Extended Data Fig. 3a–g). Depending on the initial seeding number of stem cells, blastoids scaled their total cell count and tissue volumes (Extended Data Fig. 3h, k, l), while preserving human-like blastocyst morphologies (Extended Data Fig. 3m-q). Blastoids sampled a wide range of ICM:TE ratios independently of their total cell count (Extended Data Fig. 3i, j) and independently formed human-blastocyst-like tissue morphologies (Extended Data Fig. 3r–u).

The ICM tissue separates into the epiblast (EPI) and primitive endoderm (PrE) during blastocyst maturation^32,14^. Though ICM morphologies remained species-specific regardless of the blastocyst stage (Fig. 1 n,o; Extended Data Fig. 1f,g,j,k), we observed that the PrE cell number and the EPI:PrE ratio showed at most moderate correlations with ICM geometries: the mouse ICM interface ratio increased with PrE formation, possibly reflecting concomitant blastocoel expansion^34^ (Extended Data Fig. 2g-l). Indeed, blastocoel expansion affected only the murine ICM interface ratio significantly (Extended Data Fig. 2n,o) and no other shape descriptor (Fig. 1g,i,j; Extended Data Fig. 1d–k), suggesting that the murine ICM is more easily stretched by the expanding blastocoel, but excluding differences in cavity size as the origin of the species-specific morphologies (Fig. 1d–k). Taken together, across all axes examined (cell numbers, lineage proportions and cavity sizes), species-specific tissue morphologies were preserved, pointing to possible mechanical differences.

### Contractility shapes the inner cell mass and trophectoderm tissues

To probe the potential role of mechanical forces, we first approximated the compactness^26^ of the apolar ICM tissues by measuring the external contact angles between neighbouring ICM cells at the interface_ICM-Cavity_ (Fig. 2a, b). Human blastocysts exhibited wider ICM-ICM contact angles than those of mice, a phenotype also observed in human blastoids (Fig. 2b), suggesting that human ICM tissues are more compacted, possibly due to their free surfaces being under higher tension relative to cell–cell contacts. Tensions at the cell surface are generated by the contractile actomyosin cortex^26,35,36^. When characterising the subcellular distribution of F-Actin and phosphorylated non-muscle myosin IIA (pNMYIIA) and non-muscle myosin IIB (NMYIIB) in ICM tissues, we observed consistent F-Actin enrichment at ICM cell surfaces across the three models (Extended Data Fig. 4a) but pNMYIIA and NMYIIB were significantly enriched at free surfaces in the ICM of human blastoids (Fig. 2c; Extended Data Fig. 4b). Whether contractile forces causally influenced compaction of the ICM tissues was assessed by quantifying a compaction parameter^26^ that confirmed a linear relationship in both species (Fig. 2d and Extended Data Fig. 4c). In line with this, global inhibition of contractility, using the ROCK inhibitor Y-27632, abrogated the dome shape of the ICM in human blastoids together with an increase of ICM-TE contact angles and a decrease of ICM-ICM contact angles (Fig. 2e). Murine ICM tissues maintained their crescent shape upon inhibition with blebbistatin (Extended Data Fig. 4d–g). On the contrary, an increase of contractility in mouse blastocysts, using the RhoA activator CN03, induced a rounding up of the ICM tissues, marked by a decrease of ICM-TE contact angles and an increase of ICM-ICM contact angles (Fig. 2f). These findings point to a mechanical and molecular basis for distinct ICM tissue morphologies: higher contractility of the human ICM promotes a dome shape, whereas lower contractility of the mouse ICM is associated with a crescent shape that likely is more permissive to deformation by the expanding blastocoel (Extended Data Fig. 2n).

**Figure 2.**
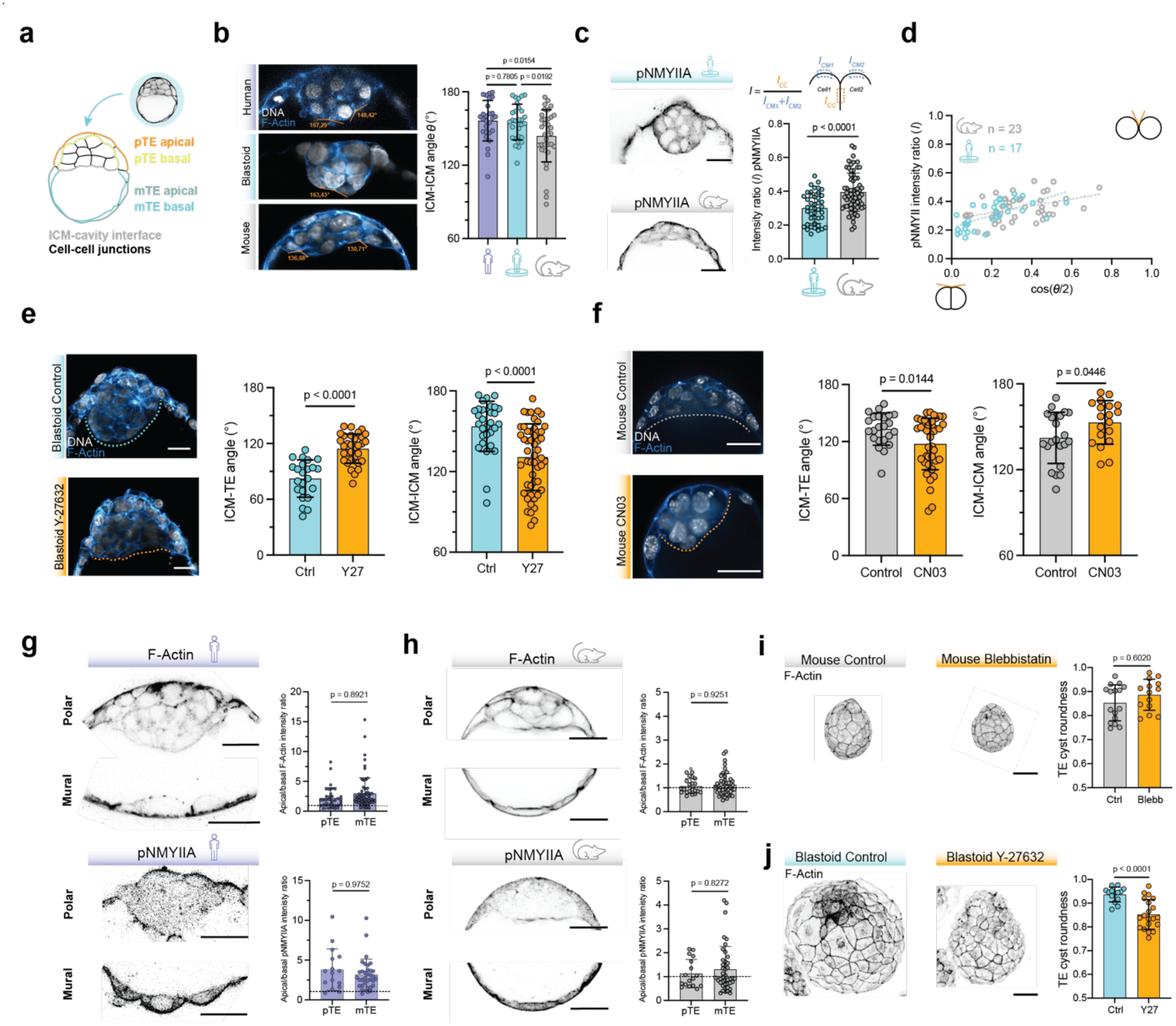
The actomyosin cortex displays species-specific enrichment patterns in the ICM and TE tissues. **a**) Schematic highlights surfaces of a blastocyst. **b**) E6 human blastocyst, D4 human blastoid and E4 mouse blastocyst immunostained for F-Actin (blue) and DNA (grey) (right) with external contact angles between individual ICM cells (ICM-ICM contact angle θ) marked in orange, left. ICM-ICM contact angle measurements (32 contacts from 15 human embryos, mean = 156.8° ± 17.02°, 29 contacts from 15 human blastoids mean = 155.1° ± 15.87° and 35 contacts from 15 mouse embryos mean = 141.1° ± 22.07°). **c**) Immunofluorescence staining of pNMYIIA (black) at equatorial plane of polar region of D4 human blastoid and E4 mouse blastocyst, left. Intensity ratio (*I*) of pNMYIIA signal between the cell–cell (*I*_CC_) and cell–medium interfaces (*I*_CM1_+ *I*_CM2_) of ICM tissues, right (43 contacts of 17 human blastoids and 66 contacts of 23 mouse blastocysts). **d**) Compaction parameter of the ICM: pNMYIIA intensity ratio (*I*) as a function of the cosine of θ/2. Pearson correlations R = 0.6650 for human blastoids (32 contacts from 17 human blastoids, P < 0.0001) and R = 0.4041 for mouse blastocysts (42 contacts from 23 mouse embryos, P = 0.0080) **e**) Immunofluorescence image of control D4 human blastoid and Y-27632 treated blastoid stained for DNA (grey) and F-Actin (cyan) with dotted lines marking the outline of interface_ICM-Cavity_. ICM-TE angle and ICM-ICM contact angle measurement of control and Y-27632 treated D4 human blastoids (Control: 23 ICM-TE contacts, 30 ICM-ICM contacts of 15 blastoids; Y-27: 32 ICM-TE contacts, 52 ICM-ICM contacts of 18 blastoids, N = 2) **f**) Immunofluorescence image of control or CN03 treated E4 mouse blastocysts stained for DNA (grey) and F-Actin (cyan) with dotted lines marking the outline of Interface_ICM-Cavity_. ICM-TE angle and ICM-ICM contact angle measurement of control and CN03 treated E4 mouse blastocysts (Control: 23 ICM-TE contacts of 17 embryos, 22 ICM-ICM contacts of 9 embryos; CN03: 48 ICM-TE contacts of 26 embryos, 19 ICM-ICM contacts of 10 embryos, N = 4). **g**) E6 human blastocysts immunostained for F-Actin (top) or pNMYIIA (bottom), left. Scale bars = 25um. Intensity ratio of F-Actin between apical and basal surfaces of pTE (35 cells) and mTE cells (70 cells) of 14 human blastocysts. Intensity ratio of pNMYIIA between apical and basal surfaces of pTE (16 cells) and mTE cells (34 cells) of 7 human blastocysts. **h**) E4 mouse blastocysts immunostained for F-Actin (top) and pNMYIIA (bottom), left. Scale bars = 25um. Intensity ratio of F-Actin between apical and basal surfaces of pTE (21 cells) and mTE cells (47 cells) of 10 mouse blastocysts. Intensity ratio of pNMYIIA between apical and basal surfaces of pTE (17 cells) and mTE cells (43 cells) of 9 mouse blastocysts **i**) Maximum intensity projections of control or Blebbistatin treated E4 mouse blastocysts, stained for F-Actin (black), right. Scale bars = 50 µm. TE cyst roundness of 16 control and 14 Blebbistatin (Blebb) treated embryos (N = 3), left. **j**) Maximum intensity projections of untreated (Ctrl) and Y-27632 (Y-27) treated D4 human blastoids stained for F-Actin (black), right. Scale bars = 50 µm. TE cyst roundness of 14 control and 20 Y-27 treated D4 human blastoids, N = 2. Human, blue; mouse, grey; blastoid, turquoise; treatment: orange; P values, Welch’s t-test (**b,c,e-j**); correlations, two-tailed Pearson test (**d**).

### An inverted polar–mural trophectoderm tension axis

Building on this observation, we questioned whether differences in actomyosin contractility could account for the shape differences of the epithelial TE cysts (Fig. 1c). The subcellular distribution of actomyosin was compared between the apical and basal surfaces of individual TE cells of the polar and mural regions in human and mouse blastocysts (Fig. 2a). Mouse embryos displayed an equal distribution between apical and basal surfaces across the TE tissues, while human blastocysts showed apical enrichment across the whole TE cyst (Fig. 2g,h) a phenotype also observed in human blastoids (Extended Data Fig. 4h,i). Polarised contractility shapes diverse epithelial cysts^37,38^ leading us to test whether apical actomyosin polarisation in human TE cysts was required for cyst roundness. We reduced apical actomyosin in human blastoids by applying Y-27632, which abrogated the TE cyst symmetry (Fig. 2j; Extended Data Fig. 4i), while blebbistatin treatment of mouse blastocysts did not alter their oval cyst shape (Fig. 2i). These data suggested that the species-specific apical actomyosin enrichment spanning the human TE cyst promotes the roundness of the human TE cyst while homogenous levels between apical and basal surfaces permit the acquisition of an asymmetric, mouse-like TE cyst shape.

To test whether the differences in cellular contractility suffice to generate species-specific blastocyst tissue shapes, we developed three-dimensional (3D) active-foam models^27,36,39^ for both species. There, every cell and the blastocoel are pressurised regions bounded by interfaces of defined surface tensions (Fig. 3a), with each shape being a mechanical equilibrium computed at fixed cell and blastocoel cavity volumes (Fig. 3b,c; Methods; Supplementary Note). Starting from a blastocyst-like structure without species-specific features and all surface tensions equal, we first adjusted the total cell counts, ICM:TE ratio and ICM:blastocoel volumes for an E6 human blastocyst and an E4 mouse embryo (Fig. 1l, Extended Data Fig. 2a-c, f). In a second step, the surface tensions at TE-TE, ICM-ICM and ICM-TE junctions were constrained, based on contact angle measurements (Fig. 1f, 2b; Extended Data Fig. 4j). Taking the TE-cavity (basal) surface tension as reference (γ_TE-basal_ = 1), we could reduce the number of testable surface tensions to the apical TE tension γ_TE-apical_ and the ICM-cavity tension γ_ICM_ for both species (Fig. 3a). Next, we scanned γ_TE-apical_ and γ_ICM_ in our two models and compared simulated shapes using three descriptors not used as constraints: the TE cyst roundness, ICM interface ratio and ICM curvature (Fig. 3d,e; Extended Data Fig. 7f,i).

**Figure 3.**
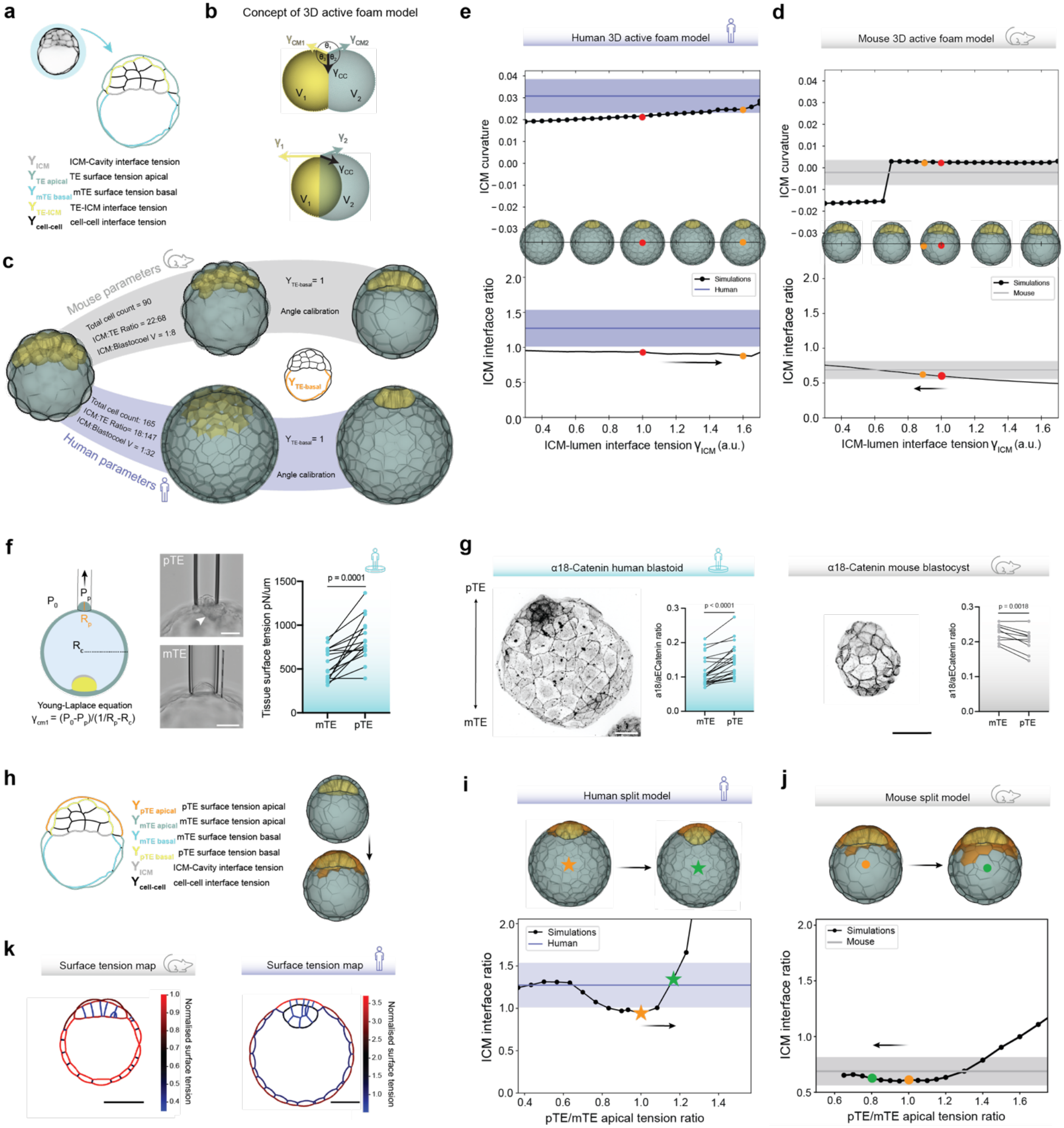
A geometry-constrained active-foam model infers higher ICM and apical TE tensions in human blastocysts. **a)** Interfacial tensions of the blastocyst model (mid-plane section): apical TE (γ_TE-apical_), basal TE (TE–blastocoel, γ_TE-basal_), ICM–blastocoel (γ_ICM_), TE–ICM (γ_TE-ICM_) and cell–cell (γ_cell-cell_) tensions. **b)** Cell doublet with cell–medium tensions γ_1_, γ_2_, contact tension γ_c_, volumes V_1_, V_2_ and contact angles, before and after reaching mechanical equilibrium. **c**) Simulation pipeline: starting from an embryo with equal tensions, cell numbers and blastocoel volumes are set to measured mouse (top) or human (bottom) values, and tensions are then constrained by the measured contact angles, yielding the reference mouse (red dot) and human (red star) embryos; inset, mid-plane section. **d**) Mouse model: simulated ICM curvature (top) and ICM interface ratio (bottom) as a function of the ICM–blastocoel tension γ_ICM_ (relative to γ_TE-basal_) at γ_TE-apical_ = 1.0; reference (red dot) and best fit (orange dot); insets, 3D renders at γ_ICM_ = 0.4, 0.7, 1.0, 1.3 and 1.6. **e**) Same as d for the human model at γ_TE-apical_ = 3.0 (reference and best fit, red and orange stars). **f**) Micropipette aspiration of human blastoids: schematic (left; the mTE is probed), representative brightfield images of the pTE and mTE during aspiration (middle; arrow, ICM) and tissue surface tensions of the pTE and mTE measured in human blastoids (right; 16 blastoids, N = 3; lines connect measurements of the same blastoid). **g**) Immunofluorescence staining of the tension-dependent α-18 epitope of α-catenin in a human blastoid (left) and a mouse blastocyst (right), and junctional α-18 signal normalised to total α-catenin at polar and mural TE junctions (23 human blastoids, N = 3; 16 mouse blastocysts, N = 2; lines connect values of the same sample). **h**) Split model: the TE cells contacting the ICM (14 in mouse, 15 in human) are converted to pTE and the other TE cells to mTE, introducing separate apical and basal tensions for the pTE and mTE (γ_pTE-apical_, γ_mTE-apical_, γ_pTE-basal_, γ_mTE-basal_). **i**) Human split model: ICM interface ratio as a function of the pTE/mTE apical tension ratio; homogeneous best fit (orange star) and split best fit (green star; ratio 1.17), with 3D renders above. **j**) Same as i for the mouse model; homogeneous best fit (orange dot) and split best fit (green dot; ratio 0.8). **k**) Mid-plane sections of the split best fits with tensions colour-coded relative to γ_mTE-basal_ = 1: mouse (left), with higher tension in the mTE and similar apical and basal tensions; human (right), with tension concentrated apically and in the pTE. Scale bars = 50 µm. Shaded areas, measured mean ± s.d. (mouse, grey; human, blue); arrows, path from reference to best fit. P values, two-tailed paired Student’s t-test (**f,g**).

For the mouse, all three shape parameters were reproduced with apical and basal TE surface tensions of equal magnitude (γ_TE-apical_ = γ_TE-basal_ = 1) and a lower ICM tension (γ_ICM_ ≈ 0.9) (Fig. 3d; Extended Data Fig. 7f). The fitted surface tensions also predicted the stretching of the mouse ICM during blastocoel expansion (Extended Data Figs. 2m-o and 7a–c). The rounder human TE cyst required an apical TE surface tension ≈3-fold higher than the basal one (γ_TE-apical_ = 3; Extended Data Fig. 7i), consistent with the quantified apical actomyosin enrichment and the functional perturbations thereof (Fig. 2g,j; Extended Data Fig. 4h,i). The convex ICM curvature of the human blastocyst, the only descriptor sensitive to changes of γ_ICM_ in the human simulation, was approached for an ICM tension ≈1.7-fold higher than in the mouse model (γ_ICM_ ≈ 1.55 versus 0.9; Fig. 3e). However, no parameter pair fully reproduced the human ICM shape: the simulated ICM interface ratio remained below one across the entire parameter space, indicating that, under the measured contact-angle constraints, a mechanically uniform TE cannot generate the human ICM geometry (Fig. 3e; Extended Data Fig. 7h).

This suggests a possible mechanical difference between the polar and mural TE in human blastocysts. To directly test this, we measured the surface tensions of TE poles of individual human blastoids using micropipette aspiration^40^. We recorded an average surface tension of 530.18 ± 177.51 pN µm^−1^ in the mTE of human blastoids, while the pTE tissue bore a ∼1.5-fold higher tension of 804.66 ± 236.93 pN µm^−1^ (Fig. 3f). Notably, mouse blastocysts display a surface tension asymmetry along the polar-mural axis with the abembryonic mTE bearing the higher tension^28^. Consistently, immunostaining with α18, an antibody recognising a tension-dependent epitope of α-catenin,^41,42^ corroborated the inversion of the polar–mural tension asymmetry between human blastoids and mouse blastocysts (Fig. 3g).

These findings implicate differential surface tensions of the TE as a possible basis for species-specific blastocyst morphologies. To understand whether differences in contractile forces could underlie the measured surface tension differences between TE poles we compared normalised signal intensities at all TE surfaces for each species. As expected, actomyosin signals were equally enriched at apical and basal surfaces of the mTE tissues of mouse blastocysts, consistent with reported surface tension patterns^28^ (Extended Data Fig. 5a,b). In human blastocysts and blastoids, F-Actin was apically enriched, specifically in pTE cells (Extended Data Fig. 5a). NMYIIA did not follow this pattern precisely as it was proportionally enriched at the apical surface of the mTE (Extended Data Fig. 5b). The same discrepancy between F-Actin and myosin signals were observed at TE junctions in human samples, but not in mice (Extended Data Fig. 5c,d). However, the distribution of adherens junction proteins and phospho-Ezrin-Radixin-Moesin (pERM), a plasma membrane to cortex linker^43^, consistently reflected regional differences in surface tensions in both species, with enrichment at cell junctions in regions of higher tension (Extended Data Fig. 5e-h).

The convergence of surface tension measurements, F-Actin and mechanosensitive protein expression patterns encouraged us to let the apical tensions of pTE and mTE differ in the theoretical models (Fig. 3h). The simulated mouse-specific tissue shapes did not improve significantly by introducing the TE split and remained within measured ranges for pTE/mTE tension ratios up to ≈1.2. The best match was given by a slightly mural-dominant ratio of 0.8 (Fig. 3j,k). By contrast, in the human model, a ≈17% higher apical pTE than mTE tension raised the ICM interface ratio to its experimentally measured value and reproduced the dome-shaped ICM, while keeping TE cyst roundness and ICM curvature within measured ranges (Fig. 3i,k; Extended Data Fig. 7k,l). A lower apical pTE tension (ratio ≲ 0.65) also raised the human ICM interface ratio, with cyst roundness at the lower edge of the measured range (Extended Data Fig. 7l) but was excluded by the tension measurements (Fig. 3f). We therefore conclude that an inversion of the tissue surface tension between pTE and mTE contributes to the species-specific blastocyst shapes, and that a polar-dominant TE surface tension, together with a more contractile ICM tissue, could generate the human blastocyst morphology.

### Surface tension times polar trophectoderm morphogenesis

Both species develop a multilayered trophoblast stem-cell reservoir on the polar side, which gives rise to the placental trophoblast and is thus essential for implantation and placentation^13,21,15^. In mice, this pTE morphogenesis is initiated after implantation, once the tension of the mTE is released, through increased apical contractility^12,1,24,2^, whereas in humans it is initiated before implantation^21,22^, by an unknown mechanism. Because the TE tension axis is inverted between species, with the highest tension already in the human pTE, we hypothesised that elevated contractility of the human pTE could allow its morphogenesis to start before implantation, without requiring the implantation-dependent release of mural tension that precedes it in mice^1,2^. To test this, we first quantitatively compared pTE morphogenesis of mice to humans: In pre-implantation mouse blastocysts mTE cells clustered closer than pTE cells (Extended Data Fig. 6a). Upon implantation, tension in the mTE is released, allowing pTE cells to passively relax and crowd as they transition from a squamous to a cuboidal shape between E4 and E5^1,2,12,23,24^ (Extended Data Fig. 6c–e). Subsequently, a contractile apical actomyosin domain forms in pTE cells (Extended Data Fig. 6f,g), that promotes their crowding and transition to a columnar shape while contributing to the formation of a multilayered pTE tissue (extraembryonic ectoderm) by E5.5^12,24,1,2^ (Extended Data Fig. 6c). In contrast, at early pre-implantation stages, human blastocysts (E5) already displayed a less squamous, more densely packed pTE and cells reached a predominantly columnar morphology by late E6, when some pTE cells had begun to internalise toward the ICM, marking the onset of multilayering (Fig. 4a–c; Extended Data Fig. 6a,b). Extending human blastoid culture from 4 to 5 days (D4 and D5 respectively, Fig. 4e, see Methods) was sufficient to recapitulate human pTE morphogenesis in vitro (Fig. 4e-g,). In human blastocysts and blastoids, pTE morphogenesis correlated with apical actomyosin enrichment (Fig. 4d,h,i), as observed in mouse embryos (Extended Data Fig. 6f–g) supporting a shared morphogenetic mechanism.

**Fig. 4.**
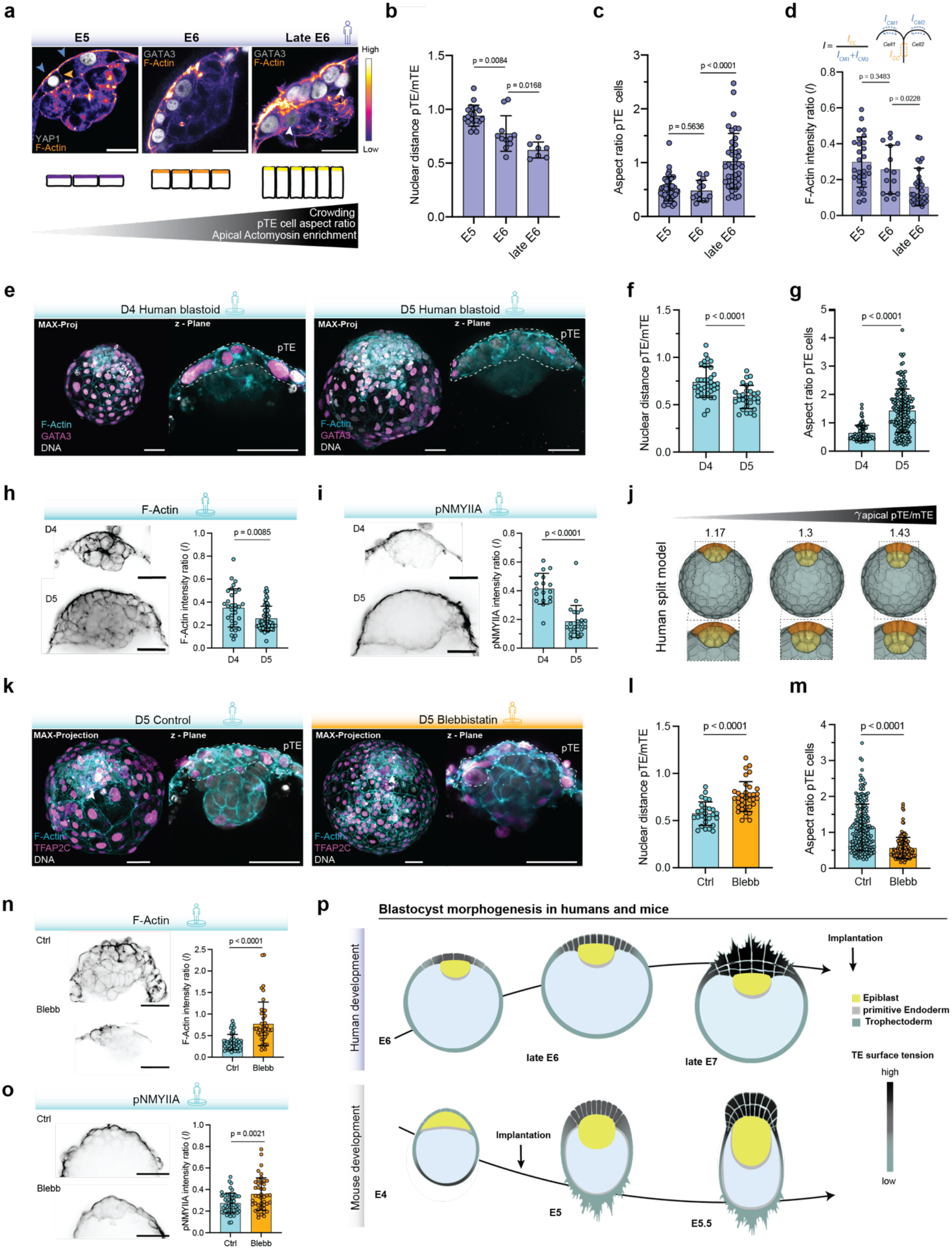
High apical contractility is sufficient to drive polar trophectoderm morphogenesis in human blastocysts. **a)** Polar regions from E5, E6 and late E6 human blastocysts immunostained for a TE marker in grey (YAP1 or GATA3) and F-Actin whose intensity is indicated by a colour gradient, top. Schematic depicts the squamous-to-columnar cell shape transition and progressive crowding of pTE cells, correlating with increased apical actomyosin enrichment in developing human blastocysts from E5 to late E6, bottom. **b**) Relative nuclear distance of pTE cells in individual human blastocysts over the course of pre-implantation stages, as a proxy for global TE tissue organisation (E5 = 20 embryos, E6 = 11 embryos and late E6 = 7 embryos). A nuclear distance of < 1 indicates a more densely packed pTE tissue. **c**) Aspect ratio of pTE cells (height/width) over the course of human pre-implantation stages. A ratio <1 indicates a squamous pTE shape, a ratio = 1 indicates a cuboidal cell shape and a ratio > 1 results from a columnar cell body (41 pTE cells of 9 E5 embryos, 14 pTE cells of 5 E6 embryos and 40 pTE cells of 4 late E6 embryos). **d**) Intensity ratio (*I*) of F-Actin between the cell–cell (*I*_CC_) and cell–medium interfaces (*I*_CM1_+*I*_CM2_) at the apical surface of pTE cells over the course of human blastocyst maturation (28 contacts of 8 E5 embryo, 15 contacts of 5 E6 embryo, 31 contacts of 5 late E6 embryo) **e**) Immunostaining for DNA (grey), the TE marker GATA3 (magenta) and F-Actin (cyan) on day 4 (D4) (left) and day 5 extended culture (D5) human blastoids (right). Maximum intensity projections showing increasing crowding of pTE cells between D4 and D5. Dotted outline in single z-plane highlights pTE tissue that undergoes a squamous-to-columnar shape transition and multilayering between D4 and D5. (**f**) Nuclear distance of pTE cells normalised to the nuclear distance of mTE cells in individual D4 (36 = D4 blastoids, N = 3) and D5 human blastoids (30 = D5 blastoids, N = 3). **g**) Aspect ratio of pTE cells (88 pTE cells of 14 D4 blastoids and 171 pTE cells of 20 D5 blastoids) **h**) Immunofluorescence staining for F-Actin of D4 (top) and D5 human blastoid (bottom) (left). Intensity ratio (*I*) of F-Actin at the apical surface of pTE cells in human D4 and D5 blastoids (31 contacts of 11 D4 blastoids and 55 contacts of 10 D5 blastoids). **i**) Immunofluorescence staining for pNMYIIA of D4 (top) and D5 human blastoid (bottom) (left). Intensity ratio (*I*) of pNMYIIA at the apical surface of pTE cells in human D4 and D5 blastoids (18 contacts of 5 D4 blastoids and 23 contacts of 5 D5 blastoids). **j**) Simulated human blastocysts at increasing pTE/mTE apical tension ratio (1.17, best fit; 1.3; 1.43) **k**) Immunofluorescence images of D5 control blastoid and Blebbistatin treated D5 blastoid stained for TFAP2C (TE marker, magenta), F-Actin (cyan) and DNA (Hoechst, grey). Scale bar = 50um. **l**) Relative nuclear distance of pTE cells in individual D5 human blastoids placed in control media or media supplemented with Blebbistatin (27 control and 35 Blebbistatin-treated D5 blastoids, N = 4). **m**) Aspect ratio of pTE cells (height/width) of D5 human blastoids placed in control media or media supplemented with Blebbistatin (211 pTE cells of 21 control D5 blastoids and 191 pTE cells of 24 Blebbistatin treated D5 blastoids). **n**) Intensity Ratio (*I*) of F-Actin at apical surfaces of pTE cells in human D5 placed in control media or media supplemented with Blebbistatin (53 contacts of 10 control D5 blastoids and 43 contacts of 12 Blebbistatin treated D5 blastoids). **o**) Intensity ratio (*I*) of pNMYIIA at apical surfaces of pTE cells in human D5 placed in control media or media supplemented with Blebbistatin (53 contacts of 10 control D5 blastoids and 43 contacts of 12 Blebbistatin treated D5 blastoids). **p**) Schematic representing how tissue surface tension in the TE poles of human and mouse blastocysts regulates the heterochronic onset of pTE morphogenesis. In human blastocyst pTE tissue surface tension is elevated relative to the abembryonic mTE, allowing for a squamous to columnar cell shape transition, cell crowding and multilayering of the pTE before implantation at late E7. The mouse blastocyst shows higher tissue surface tension in the mTE before implantation and only after implantation does surface tension in the pTE increase which facilitates a conserved morphogenetic program of squamous to columnar cell shape transition, cell crowding and multilayering of the pTE after implantation between E4.75 to E5.5. Human, blue; mouse, grey; blastoid, turquoise; treatment: orange; Bars, mean ± s.d.; P values, Welch’s t-test (**b–d, f–i, l–o**).

To test whether increasing apical surface tension would be sufficient to initiate pTE morphogenesis, we used our 3D foam model of the E6 human blastocyst. Gradually increasing the apical pTE/mTE tension ratio from its best-fit value of 1.17 to 1.43 resulted in a squamous to columnar pTE cell shape transition, crowding, and a displacement of the ICM further into the blastocoel (Fig. 4j, Supplementary Video 1), as observed in pre-implantation human blastocysts, blastoids (Fig. 4a-g) and post-implantation mouse embryos (Extended Data Fig.6c). Inhibition of apical contractility during human blastoid and mouse embryo culture prevented pTE morphogenesis in both species (Fig. 4k-o, Extended Data Fig. 6h-l). Thus, elevated apical surface tension, generated by actomyosin contractility, is a shared mechanism of pTE morphogenesis which, consistent with the inverted polar–mural TE tension axis, is engaged before implantation in humans but only after implantation in mice. Together, these results identify differences in tissue mechanics as a basis for species-specific blastocyst shapes and for the heterochronic morphogenesis of the polar trophectoderm (Fig. 4p).

## Discussion

Using a systematic morphometric, mechanical and theoretical characterisation of mouse and human blastocysts/blastoids we uncovered that their divergent tissue morphologies are established from the onset of blastulation and reflect species-specific differences in cortical surface tension. The central features are an inversion of the polar–mural TE tension axis between species (mural-dominant in the mouse, polar-dominant in the human) and higher contractility of the human ICM tissue which together result in distinct blastocyst tissue shapes; the TE tension axis further correlates with the relative timing of pTE morphogenesis. These findings provide a basis for how mechanics may have evolved between species to shape distinct morphological phenotypes^44^ and impact developmental timing.

Notably, we find that the dominant tension pole of the TE coincides with the implanting poles - mural in mice^10^, polar in humans^20^. This opens the possibility that contractile forces could contribute to the mechanical^45,46^ and cellular^47^ mechanisms of implantation while raising the question of how such inverted TE tension axes are genetically encoded. Formation of a multilayered trophoblast compartment on the polar side is not specific to humans and mice^48,49^. It remains to be addressed whether elevated apical contractility is a conserved first step of pTE morphogenesis across mammals and how temporal differences in pTE morphogenesis may relate to distinct implantation strategies^50^.

Together with previous work^36,45,46^, our study underscores the relevance of tissue mechanics for human reproductive research. Qualitative assessment of gross blastocyst morphology remains the primary non-invasive criterion for embryo selection and for predicting implantation success in assisted reproduction^51–56^. We show that tissue morphometrics report surface tension ratios, opening the way to quantitative non-invasive^27,57^, mechanics-based^36,46^ embryo assessment. Here, we analysed high-quality human blastocysts (grade AA according to Gardner and Schoolcraft^58^). Lower quality embryos display variable tissue morphologies^54–56,58^, highlighting the need to relate morphometric parameters directly to clinical outcomes and study a possible mechanical origin of poor blastocyst morphology.

Direct tension measurements were performed on human blastoids as human blastocysts are scarce. While these data provide quantitative benchmarks for human stem-cell-based blastocyst models^30,59–63^, measuring surface tensions in human embryos and perturbing them specifically in the polar or mural TE will be needed to establish causally how the heightened pTE surface tension is linked to human-specific implantation^45,50^. Taken together, our findings identify measurable surface tensions as control parameters of the shape and relative timing of mammalian blastocyst morphogenesis and suggest that the evolution of distinct implantation and placentation strategies may be encoded, at least in part, in the mechanical patterning of the trophectoderm.

## Supporting information

Supplementary data_Theory

## Author Contributions

T.M.S., N.E., H.T. and N.C.R. conceived the study; H.T. and N.C.R. supervised the project; T.M.S., M.T. and N.H. designed and performed experiments, N.E. and H.T. designed and performed the theoretical work; K.E.C., R.Q., J.S., O.D.W., C.P.H., E.H, D.P. and H.V.d.V. helped with experiments; M.R., P.S., A.B., L.D. shared human blastocyst imaging data; H.H.K, E.G. shared extended culture protocol; T.M.S. analysed data; T.M.S., H.T. and N.C.R wrote the manuscript.

## Acknowledgements

We thank past and present members of the Rivron, Turlier and Pinheiro labs for their comments and discussions. H.T. and N.E were supported by the CNRS and Collège de France. H.T. received funding from the European Research Council (ERC) under the European Union’s Horizon 2020 research and innovation program (grant agreement no. 949267). N.C.R. was funded by the European Research Council (ERC) under the European Union’s Horizon 2020 research and innovation programme (ERC-Co grant agreement no. 101002317, ‘BLASTOID: a discovery platform for early human embryogenesis’). H.V.d.V and P.S. were supported by Fonds Wetenschappelijk Onderzoek (FWO), Flanders, in the name of H.V.d.V. (FWO AL1043, G075222N), Methusalem (OZRMETH9, VUB) and ‘Wetenschappelijk Fonds Willy Gepts’ (UZ Brussel WFWG142). M. R. was supported by FWO 1133622N. M.T. was supported by EUTOPIA (Warwick University-VUB). The research of O.D.W. was supported by the NIH (NIH GM118167). This research was supported by efforts and contribution of the Vienna BioCenter BioOptics Team in particular Alberto Moreno, Pawel Parsierbek and Gabriele Bradamante and the Scientific Service Units (SSU) of ISTA through resources provided by the Imaging & Optics Facility (IOF). We thank Professor Dr. Nagafuchi from the Nara Medical University for kindly providing us the anti-α-catenin α18 antibody for our study. We are grateful to Sabine Jungwirth for managing the mouse colonies and the great teamwork. Our gratitude goes to Chloé Roffay for early discussion on the project direction and the many insightful conversations.

## Declaration of generative AI and AI-assisted technologies in the manuscript preparation process

We acknowledge that during the preparation of this work, the authors used ChatGPT version GPT-5.6 Luna and Claude Opus 5.5 to identify improvements in the writing style of individual sections. After using the tool, the authors reviewed and edited the content as needed and took full responsibility for the content of the published article.

---

**Extended Data Fig. 1.**
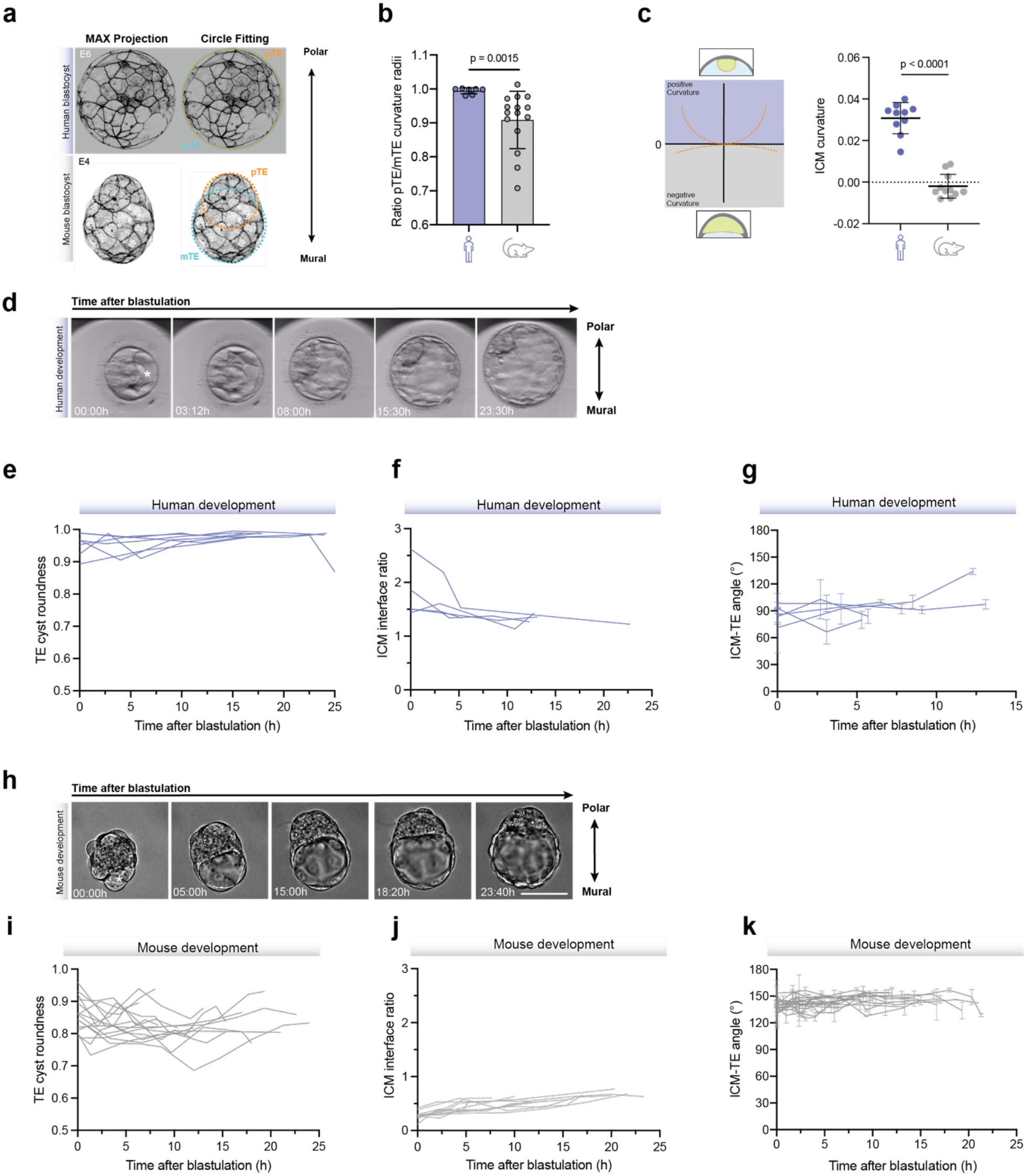
Species-specific tissue morphologies emerge at the onset of blastulation and persist throughout blastocyst maturation. **a**) Maximum intensity projection of E6 human blastocyst (top right) and E4 mouse (bottom right) and the same images overlaid with two circles fitted to the polar (orange) and mural (turquoise) TE poles (left) **b**) pTE/mTE curvature ratio describes the relation of the curvature of the polar to the curvature of the mural pole of the TE cysts of E6 human (n = 7) and E4 mouse blastocysts (n = 15). **c**) Schematic exemplifying positive and negative curvature measurements on interface_ICM-Cavity_, left). Curvature measurements of E6 human (n = 9) and E4 mouse blastocysts (n = 11). **d**) Time-lapse recording of a developing human blastocyst **e**) Time course of the TE cyst roundness of 5 individual human blastocysts. The timeline begins from the first possible measurement **f**) Time course of the ICM interface ratio of 5 individual human blastocysts. **g**) Time course of the ICM-TE angle of 5 individual human blastocysts. **h**) Representative time course recording of a developing mouse blastocyst (**i**) Time course of the TE cyst roundness of 15 individual mouse blastocysts (N = 2). The timeline begins from the first possible measurement **j**) Time course of the ICM interface ratio of 11 individual mouse blastocysts (N = 2). **k**) Time course of the ICM-TE angle of 16 individual mouse blastocysts (N = 2). Human, blue; mouse, grey; Bars, mean ± s.d.; P values, unpaired Welch’s t-test (**b,c**)

**Extended Data Fig. 2.**
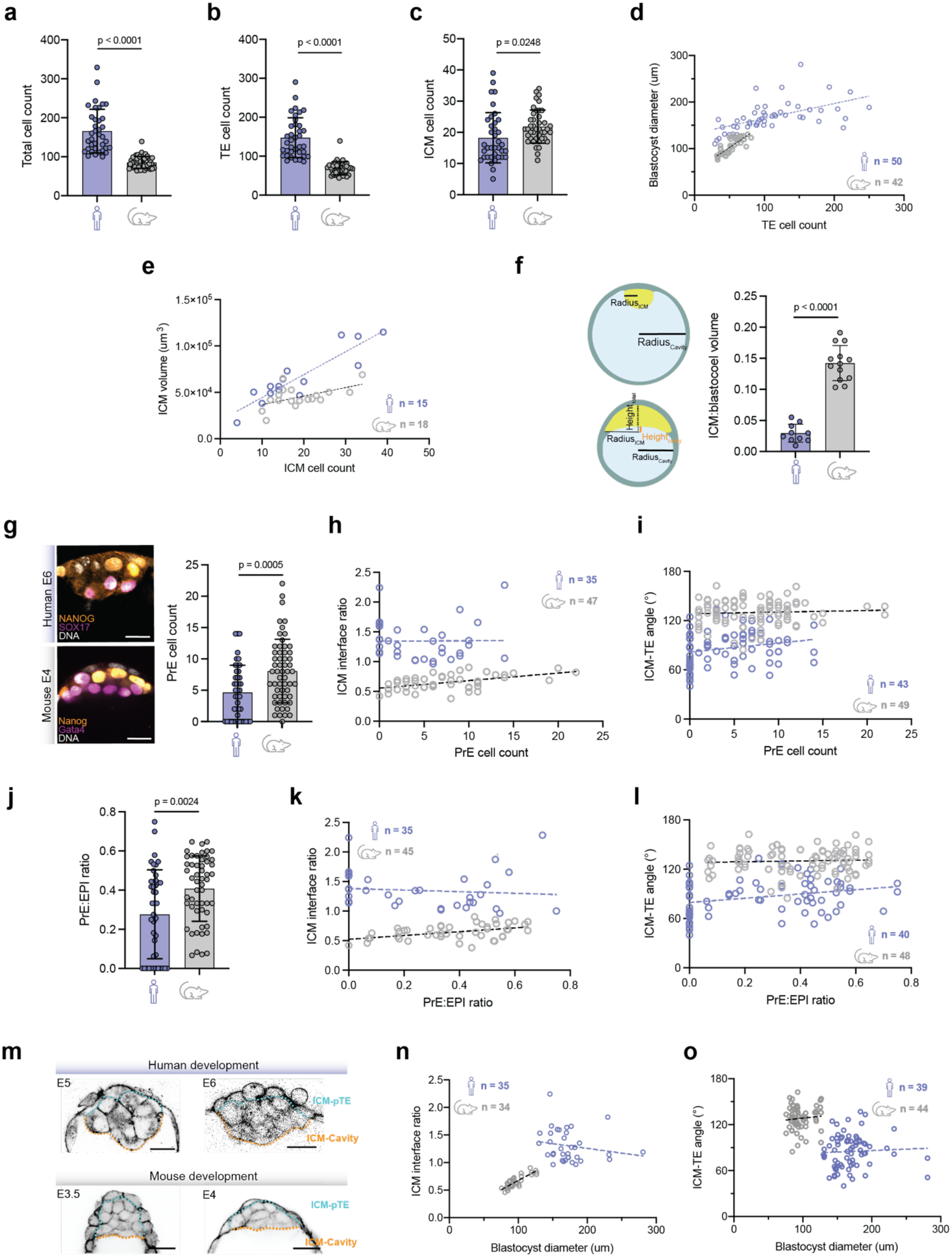
Species-specific cell count and lineage compositions do not account for distinct blastocyst tissue morphologies. **a**) Total cell count of E6 human (n = 37) and E4 mouse blastocysts (n = 41). **b**) TE cell count of E6 human (n = 37) and E4 mouse blastocysts (n = 42) **c**) ICM cell count of E6 human (n = 37) and E4 mouse blastocysts (n = 42) **d**) Blastocyst diameter (um) as a function of the TE cell count. Pearson correlations R = 0.5557 for human blastocysts (n = 50, P < 0.0001) and R = 0.8111 for mouse blastocysts (n = 42, P < 0.0001) **e**) ICM tissue volume (um^3^) as a function of the ICM cell count. Pearson correlations R = 0.9019 for human (n = 15, P < 0.0001) and R = 0.6587 for mouse blastocysts (n = 18, R = 0.0030). **f**) Schematics depicting estimation of ICM and blastocoel volume based on radius and height of the tissues in human (top) and mouse (bottom) blastocysts (left; see Methods). Ratio of ICM volume to blastocoel volume of E6 human (n = 10) and E4 mouse blastocysts (n = 12), statistics calculated by two-tailed unpaired Student’s t-test. **g**) Immunostainings of E6 human blastocyst (top) showing NANOG (EPI), SOX17 (PrE) and DNA (Hoechst) and E4 mouse blastocyst showing NANOG (EPI), GATA4 (PrE) and DNA (Hoechst). Scale bars = 20um. Cell count of PrE cells in E6 human (n = 43 embryos) and E4 mouse blastocysts (n = 57 embryos), left. **h**) ICM interface ratio as a function of the PrE cell count. Pearson correlations R = 0.008214 for human (n = 35, P = 0.9626) and R = 0.5189 for mouse blastocysts (n = 47, P = 0.0002). **i**) ICM-TE angle as a function of the PrE cell count. Pearson correlations R = 0.2160 for human (76 contacts of 43 embryos, P = 0.0609) and R = 0.03909 for mouse blastocysts (90 contacts of 49 embryos, P = 0.7145). **j**) Ratio of PrE cells to EPI cells (PrE:EPI ratio) in the ICM of E6 human (n = 43) and E4 mouse blastocysts (n = 57) **k**) ICM interface ratio as a function of the PrE:EPI ratio. Pearson correlations R = -0.09905 for human (n = 35, P = 0.5713) and R = 0.4587 mouse blastocysts (n = 54, P = 0.0015). **l**) ICM-TE angle as a function of the PrE:EPI ratio. Pearson correlations R = 0.2834 of human 74 contacts of 40 embryos, P = 0.0144) and R = 0.05519 of mouse blastocysts (grey, 89 contacts of 48 embryos, P = 0.6074). **m**) Representative immunofluorescence images of developing human blastocysts (E5 and E6, top) and mouse blastocysts (E3.5 and E4, bottom) stained for F-Actin (black). The interface_ICM-pTE_ (turquoise) and interface_ICM-Cavity_ (orange) are outlined, Scale bar = 25um. **n**) ICM interface ratio as a function of the blastocyst diameter (um). Pearson correlations R = 0.8389 mouse blastocysts (34 blastocysts, P < 0.0001) and R = -0.1830 for human blastocysts (35 blastocysts, P = 0.2926). **o**) ICM-TE contact angles as a function of the blastocyst diameter. Pearson correlations R = 0.09625 for mouse blastocysts (81 contacts of 44 embryos, P = 0.3927) and R = 0.04854 human blastocysts (73 contacts of 39 embryos, P = 0.6834). Human, blue; mouse, grey; Bars, mean ± s.d.; P values, two-tailed unpaired Welch’s t-test (**a-c, f, g, j**); correlations, two-tailed Pearson test (**d,e, h, i, k, l, n, o**).

**Extended Data Fig. 3.**
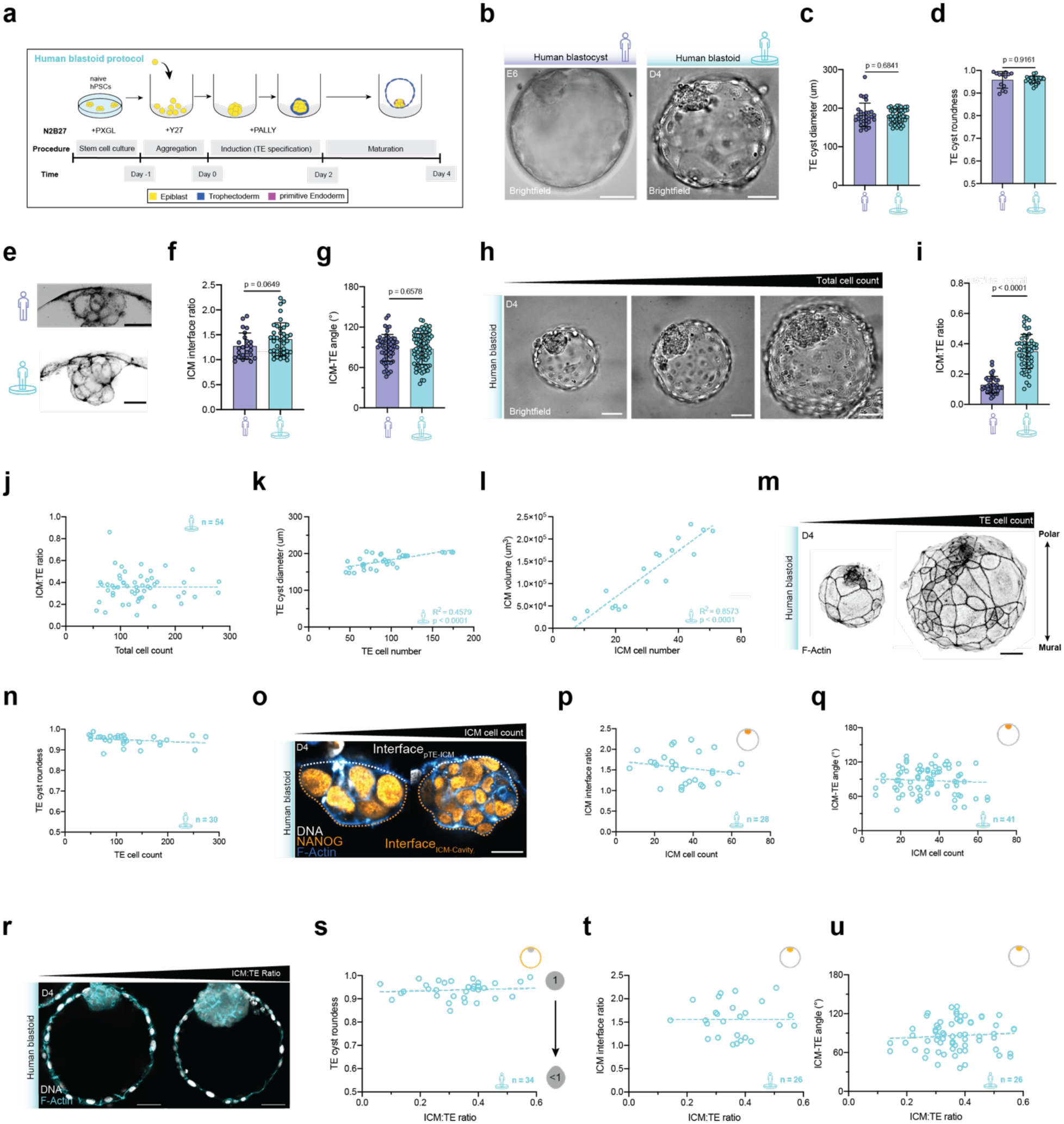
Human blastoids model E6 human blastocyst morphology. **a**) Schematic depicting workflow to generate human blastoids. Naïve human pluripotent stem cells (hPSCs) cultured under PXGL conditions are aggregated in microwell structures in N2B27 supplemented with Y-27632 for 1 day until induction of TE specification by media supplementation with A83-01, PD0325901, leukaemia inhibitory factor and lysophosphatidic acid (PALLY) for 2 days. Thereafter, structures were cultured in N2B27 only until day 4 (D4), when fully expanded blastoid with all three analogues of the founder lineages (TE, EPI and PrE) are detectable. **b**) Brightfield images of D4 blastoid (left) and E5 human blastocyst (right), scale bar = 50um. **c**) Diameter (um) of human E6 (n = 30) and D4 blastoids (n = 46) **d**) TE cyst roundness of E6 human blastocysts (n = 9 embryos) and D4 blastoids (n = 12 samples), e) Immunofluorescence images of polar region (ICM and pTE) of E6 human blastocyst (blue, top) and D4 human blastoid (cyan, bottom) stained for F-Actin (black), scale bar = 25um. **f**) ICM interface ratio measurements of E6 human blastocysts (n = 25) and D4 human Blastoids (n = 40, N = 4). **g**) ICM-TE angles of E6 human blastocysts (57 contacts of 30 embryos), D4 human blastoids (82 contacts of 41 blastoids). **h**) Representative brightfield images of D4 human blastoids of increasing total cell count, scale bars = 50um. **i**) Ratio of ICM to TE cells (ICM:TE ratio) of E6 human blastocysts (n = 37) and D4 human blastoids (n = 54, N = 4). **j**) ICM:TE ratio of day 4 human blastoids as a function of their total cell count (n = 54 blastoids, N = 4, P = 0.9691). **k**) TE cyst diameter (um) of D4 human blastoids as a function of the TE cell number. Pearson correlation R = 0.6767 for n = 54 blastoids, N = 3, P < 0.0001. **l**) ICM tissue volume (um^3^) of D4 human blastoids as a function of the ICM cell count. Pearson correlation R = 0.9559 (n = 18 blastoids, N = 4, P < 0.0001). **m**) Maximum intensity projection of D4 human blastoids with distinct TE cell counts stained for F-Actin (black), scale bar = 50um. **n**) TE cyst roundness as function of the TE cell count of D4 human blastoids (n = 30, N = 4, P = 0.2112) **o**) D4 human blastoids’ ICMs with increasing ICM cell count immunofluorescently labeled for F-Actin (blue), NANOG (orange) and DNA (grey), scale bar = 25um. **p**) ICM interface ratio as function of the ICM cell count of D4 human blastoids (n = 26, N = 3, P = 0.9920) **q**) ICM-TE angle as function of the ICM cell count of D4 human blastoids (81 contacts of 48 blastoids, P = 0.5833) **r**) Immunofluorescence stainings for F-Actin (cyan) and DNA (grey) of D4 human blastoids with distinct ICM:TE ratios, scale bars = 50um. **s**) TE cyst roundness of D4 human blastoids as a function of their ICM:TE ratios. Pearson correlation R = 0.1252 (n = 34 blastoids, N = 3, P = 0.4805) **t**) ICM interface ratio of day 4 human blastoids as a function of their ICM:TE ratio. Pearson correlation R = 0.002074 (n = 26 blastoids, N = 3, P = 0.9920) **u**) ICM–TE angle of day 4 human blastoids as a function of their ICM:TE ratio. Pearson correlation R = 0.07896 (65 contacts of 46 blastoids, N = 3, P = 0.5318). Human, blue; blastoid, turquoise; Bars, mean ± s.d.; P values, Welch’s t-test (**c, d, f, g, i**); correlations, two-tailed Pearson test (**j-l, n, p, q, s-u**)

**Extended Data Fig. 4.**
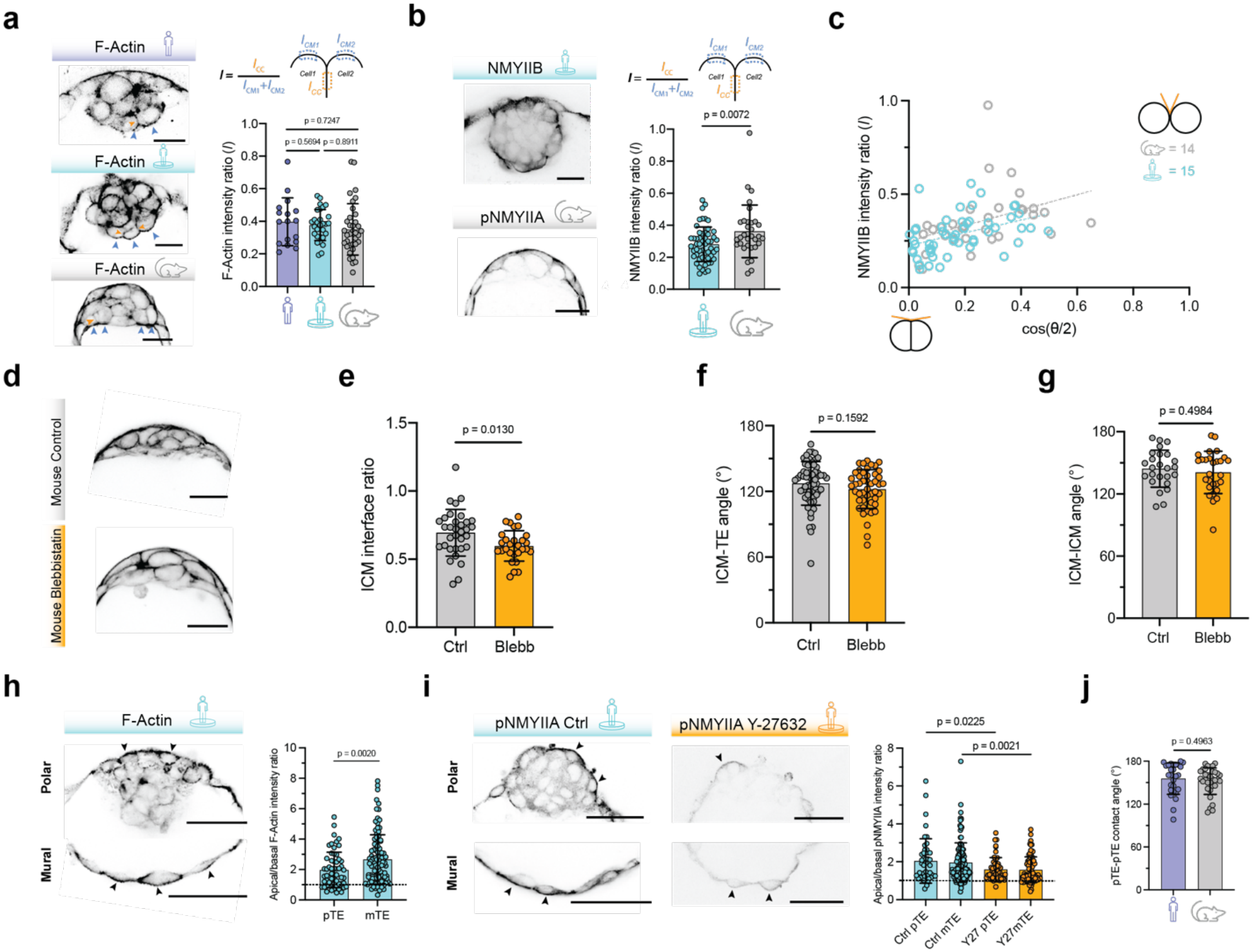
Additional characterization of the actomyosin cortex in the ICM and TE tissues. **a**) Immunofluorescence images of E6 human blastocyst, D4 human blastoid and E4 mouse blastocyst stained for F-Actin (black), scale bar = 25um. Orange arrows highlight cell-cell contacts, blue arrows highlight free cell surfaces, left. Intensity ratio of F-Actin at free surfaces of ICM cells, right (26 contacts of 12 human embryos, 50 contacts of 15 human blastoids, 35 contacts of 13 mouse embryos) **b**) Immunofluorescence image of D4 human blastoid and E4 mouse blastocyst stained for NMYIIB, scale bar = 25um, left. Intensity ratio of NMYIIB at free surfaces of ICM cells, right (53 contacts of 19 blastoids, 33 contacts of 23 mouse embryos, N = 3). **c**) Compaction parameter ICM: Intensity ratio (*I*) of NMYIIB between the cell–cell (*I*_CC_) and cell–medium interfaces (*I*_CM_) as a function of the cose of the external contact angle between ICM cells/2. Pearson correlations R = 0.4161 for human blastoids (50 contacts from 15 human blastoids, P = 0.0024) and R = 0.3868 for mouse blastocysts (31 contacts from 14 mouse embryos, P = 0.0316) **d**) Immunofluorescence images of E4 mouse blastocysts in control media (Ctrl) or media supplemented with Blebbistatin (Blebb) stained for F-Actin (black), scale bars = 25um. **e**) ICM interface ratio of mouse blastocysts in control media (n = 33 control embryos, N = 6) or media supplemented with Blebbistatin (n = 28 Blebb embryos, N = 6). **f**) ICM-TE angle measurements (64 contacts of 36 control embryos, 47 contacts of 25 blebbistatin embryos, N = 6) **g**) ICM-ICM angle measurements (25 contacts of 13 control embryos, 28 contacts of 17 Blebb embryos) **h**) Immunofluorescence images of D4 human blastoids stained for F-Actin highlighting TE of the polar and mural regions, scale bar = 50um, left. F-Actin intensity ratio between apical and basal surfaces of 58 pTE cells and 105 mTE cells of 15 human blastoids. **i**) Immunofluorescence images of D4 human blastoids in control media (Ctrl) or Y-27 supplemented media (Y-27) stained for pNMYIIA (black). Arrows indicate apically enriched pNMYIIA signal in TE cells, scale bars = 25um, left. Quantifications of pNMYIIA on apical and basal surfaces of 47 pTE cells and 121 mTE cells of 15 control blastoids (turquoise) and 52 pTE cells and 80 mTE cells of 12 Y-27 treated blastoids (orange), N = 2. **j**) pTE-pTE contact angle measurements of E6 human and E4 mouse blastocysts (27 contacts of 8 human blastocysts, 32 contacts of 18 mouse blastocysts). Human, blue; blastoid, turquoise; mouse, grey; perturbations, orange, Bars, mean ± s.d.; P values, two-tailed unpaired Student’s t-test (a, b, e-j); correlations, two-tailed Pearson test (**c**)

**Extended Data Fig. 5.**
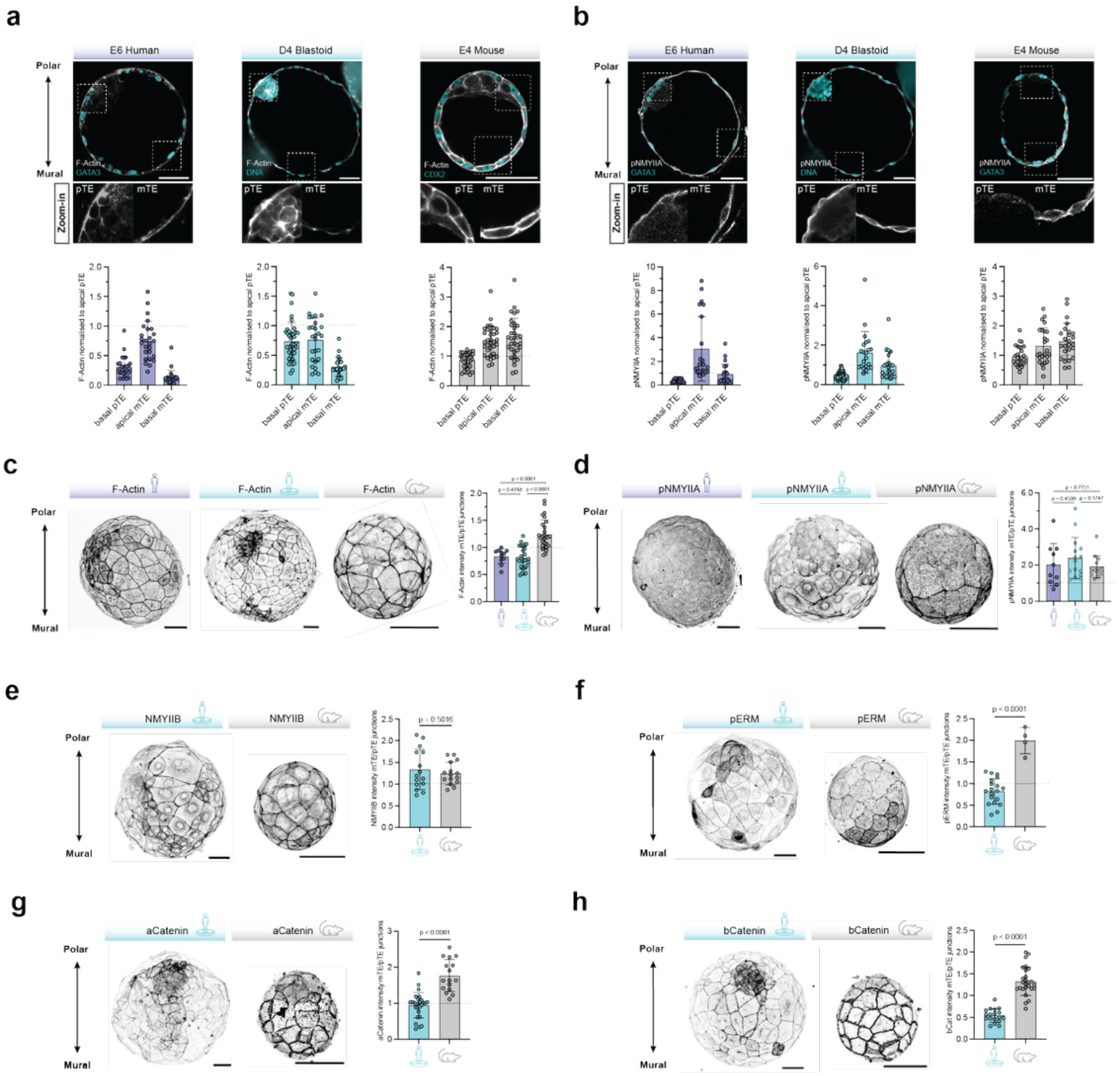
Spatial expression patterns of cytoskeletal proteins in trophectoderm tissues of human and mouse blastocysts. **a**) Immunofluorescence staining for F-Actin (white) and TE marker (GATA3/CDX2, cyan) or DNA (cyan) in E6 human blastocyst, D4 blastoid and E4 mouse blastocyst, top. Zoom-ins of F-Actin staining in polar and mural regions are presented below, scale bars = 50um. F-Actin signal intensity of TE surfaces (basal pTE, apical-, basal mTE) were normalised to signal intensity of pTE apical surface (see Methods) for all three model systems (7 human blastocysts - 27 measurements basal pTE, 26 measurements apical mTE, 26 measurements basal mTE; 18 human blastoids - 39 measurements basal pTE, 27 measurements apical mTE, 25 measurements basal mTE; 17 mouse blastocysts - 37 measurements basal pTE, 34 measurements apical mTE, 33 measurements basal mTE). **b**) Immunofluorescence staining for pNMYIIA (white) and TE marker (GATA3/CDX2, cyan) or DNA (cyan) in E6 human blastocyst, D4 blastoid and E4 mouse blastocyst, top. Zoom-ins of pNMYIIA staining in polar and mural regions are presented below, scale bars = 50um. pNMYIIA signal intensity of TE surfaces were normalised to signal intensity of pTE apical surface for all three model systems (5 human blastocysts - 22 measurements basal pTE, 22 measurements apical mTE, 22 measurements basal mTE; 24 human blastoids - 62 measurements basal pTE, 22 measurements apical mTE, 22 measurements basal mTE; 11 mouse blastocysts - 25 measurements basal pTE, 25 measurements apical mTE, 25 measurements basal mTE) **c**) Maximum intensity projections of E6 human Blastocyst, D4 human blastoid and E4 mouse blastocyst stained for F-Actin (black), scale bars = 50um, left. Ratio of F-Actin intensity between junction of the mTE and pTE tissues (see Methods) for 11 human blastocysts, 26 human blastoids, 29 mouse blastocysts. Ratio = 1 indicates equal expression, > 1 indicates enrichment at mTE junctions, < 1 indicates enriched at pTE junctions. **d**) Maximum intensity projections of E6 human blastocyst, D4 human blastoid and E4 mouse blastocyst stained for pNMYIIA (black), scale bars = 50um (left). Ratio of pNMYIIA intensity between junction of the mTE and pTE tissues for 6 human blastocysts, 15 human blastoids, 14 mouse blastocysts. **e**) Maximum intensity projections of D4 human blastoid and E4 mouse blastocyst stained for NMYIIB (black), scale bars = 50um, left. Ratio of NMYIIB intensity between junction of the mTE and pTE tissues for 15 human blastoids and 15 mouse blastocysts. **f**) Maximum intensity projections of D4 human blastoid and E4 mouse blastocyst stained for pERM (black), scale bars = 50um, left. Ratio of pERM intensity between junction of the mTE and pTE tissues for 19 human blastoids and 4 mouse blastocysts. **g**) Maximum intensity projections of D4 human blastoid and E4 mouse blastocyst stained for α-catenin (black), scale bars = 50um, left. Ratio of α-catenin intensity between junction of the mTE and pTE tissues for 28 human blastoids and 16 mouse blastocysts. **h**) Maximum intensity projections of D4 human blastoid and E4 mouse blastocyst stained for β-catenin (black), scale bars = 50um, left. Ratio of β-catenin intensity between junction of the mTE and pTE tissues for 18 human blastoids and 23 mouse blastocysts. Human, blue; blastoid, turquoise; mouse, grey; Bars, mean ± s.d.; P values, two-tailed unpaired Student’s t-test (a-h).

**Extended Data Fig. 6.**
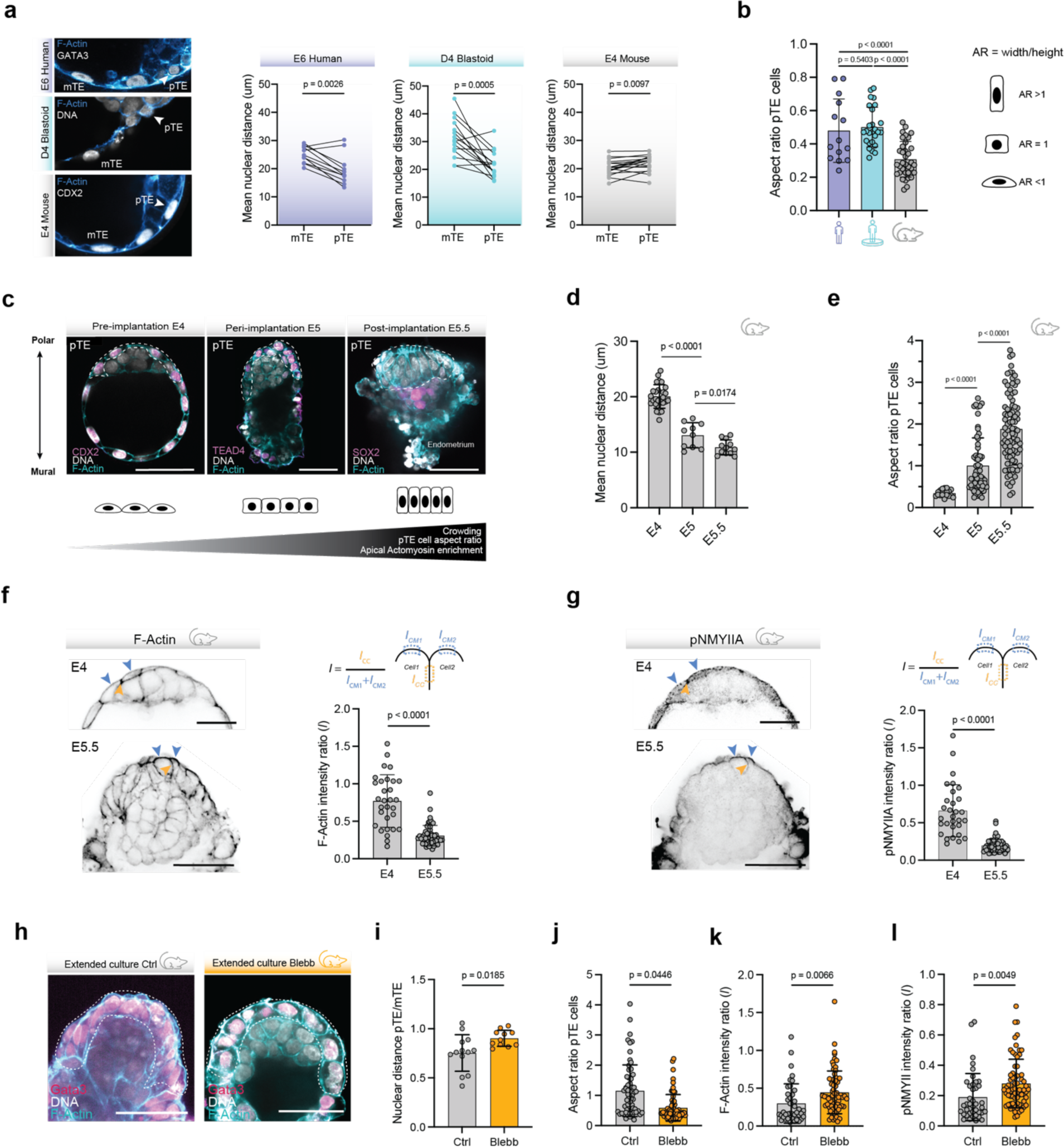
High apical contractility is sufficient to drive polar trophectoderm morphogenesis in mouse blastocysts. **a)** Immunofluorescence images of E6 human blastocyst, D4 human blastoid and E4 mouse blastocyst stained for F-Actin and TE marker (GATA3/CDX2, grey) or DNA (grey). White arrows point to pTE cells, mTE cells do not have contact with the ICM, left. Mean neighbour distance of mTE and pTE cells (um) in individual blastocysts and blastoids (11 human blastocysts, 15 human blastoids and 18 mouse blastocysts) **b)** Aspect ratio measurements of pTE cells (height/width) in 14 pTE cells of 8 E6 human blastocysts, 26 pTE cells of 13 D4 human blastoids, 34 mTE cells of 13 E4 mouse blastocysts. **c)** Immunofluorescence images of polar regions from E4, E5.0 and E5.5 mouse embryos stained for F-Actin and counterstained with a TE marker (CDX2/TEAD4, magenta) or EPI marker (Sox2, magenta) and DNA (grey), scale bar = 50um. Note, mural TE tissue of post-implantation mouse embryo is attached to endometrial tissue, top. Schematic highlights the squamous-to-columnar cell shape transition and progressive crowding of pTE cells, correlating with increased apical contractility in developing mouse blastocysts from pre-implantation E4, to peri-implantation E5.0 and post-implantation E5.5, bottom. **d**) Mean nuclear distance of pTE cells in 27 pre-implantation E4, 10 peri-implantation E5.0 and 12 post-implantation E5.5 mouse embryos. Note: Endometrial tissue is attached to mTE cells of E5.5 embryos, preventing precise nuclear distance measurements in the mural region. **e**) Aspect ratio (height/width) of 19 pTE cells of 6 E4, 62 pTE cells of 10 E5.0 and 84 pTE cells of 12 E5.5 mouse embryos. **f**) Immunofluorescence staining for F-Actin of E4 (top) and E5.5 mouse embryo (bottom), left. Intensity ratio (*I*) of F-Actin between the cell–cell (*I*_CC_) and cell–medium interfaces (*I*_CM_) of pTE tissues in mouse E4 and E5.5 embryos (30 contacts of 13 E4 and 54 contacts of 12 E5.5 embryos). **g**) Immunofluorescence staining for pNMYIIA of E4 (top) and E5.5 mouse embryo (bottom), left. Intensity ratio (*I*) of pNMYIIA between the cell–cell (*I*_CC_) and cell–medium interfaces (*I*_CM_) of pTE tissues in E4 and E5.5 mouse embryos (30 contacts of 13 E4 and 55 contacts of 12 E5.5 embryos), right. **h**) Immunofluorescence image extended culture mouse embryos in control media (Ctrl) or Blebbistatin supplemented media (Blebb) stained for Gata3 (magenta), F-Actin (cyan) and DNA (grey), scale bar = 50um. **i)** Mean nuclear distance pTE/mTE of Ctrl or Blebb treated extended culture mouse embryos (Ctrl = 13 embryos, Blebb = 11 embryos, N = 2) **j**) Aspect ratio (height/width) of 63 pTE cells of 7 Ctrl and 68 pTE cells of 9 Blebb extended culture mouse embryos, N = 1. **k**) Intensity ratio (*I*) of F-Actin between the cell–cell (*I*_CC_) and cell–medium interfaces (*I*_CM_) of pTE cells of extended culture mouse embryos in control or Blebbistatin supplemented media (65 contacts of 17 Ctrl and 45 contacts of 10 Blebb embryos, N = 2) **l**) Intensity ratio (*I*) of pNMYIIA between the cell–cell (*I*_CC_) and cell–medium interfaces (*I*_CM_) of pTE tissues in extended culture mouse embryos in culture media (Ctrl) or media supplemented with 50uM Blebbistatin (Blebb) (65 contacts of 17 Ctrl and 45 contacts of 10 Blebb embryos, N = 2). Mouse/Ctrl, grey; treatment condition, orange; scale bars = 50um, Bars, mean ± s.d.; P values, two-tailed unpaired Student’s t-test (**a,b,d-g, i-j**)

**Extended Figure 7.**
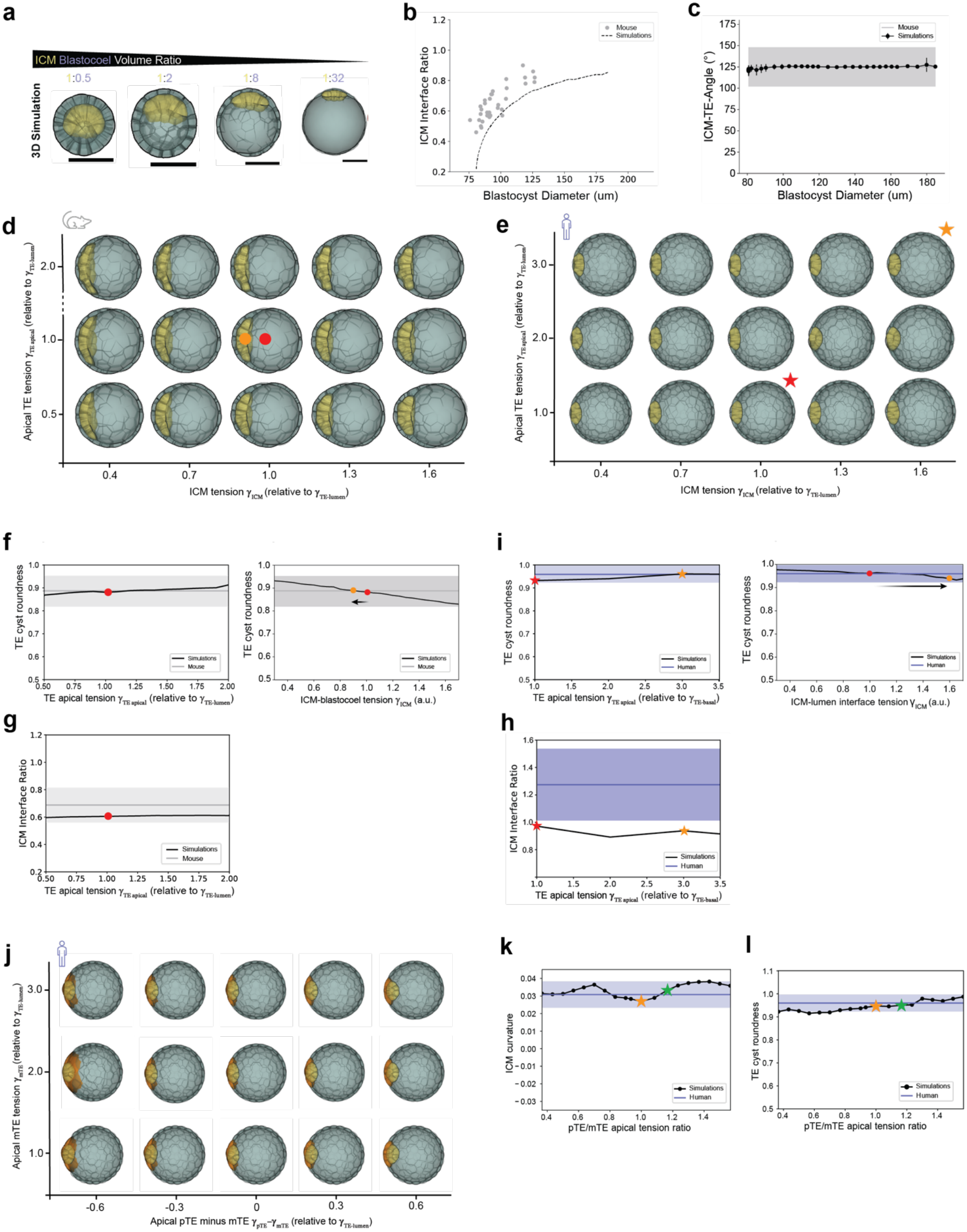
Simulated blastocoel expansion and parameter scans of the active-foam model. **a**) Simulated mouse blastocysts at increasing blastocoel volume (ICM:blastocoel volume ratio from 1:0.5 to 1:32). **b,c**) Simulated ICM interface ratio (b) and ICM–TE angle (c) of mouse blastocysts as a function of blastocyst diameter (lines), compared with measured values (b, dots; c, shaded area, mean ± s.d.). **d,e**) Simulated mouse (d) and human (e) blastocysts as a function of the apical TE tension γ_TE-apical_ and of the ICM–blastocoel tension γ_ICM_ (relative to γ_TE-basal_); red, reference embryos; orange, best fits. **f**) Simulated TE cyst roundness of the mouse model as a function of γ_TE-apical_ at γ_ICM_ = 1 (left) and of γ_ICM_ at the best-fit γ_TE-apical_ = 1.0 (right). **g,h**) Simulated ICM interface ratio of the mouse (g) and human (h) models as a function of γ_TE-apical_ at γ_ICM_ = 1. **i)** Same as f for the human model (right: at the best-fit γ_TE-apical_ = 3.0). **j**) Simulated human split-model blastocysts as a function of the apical mTE tension γ_mTE-apical_ and of the difference between apical pTE and mTE tensions (γ_pTE-apical_ − γ_mTE-apical_). **k,l**) Simulated ICM curvature (k) and TE cyst roundness (l) of the human split model as a function of the pTE/mTE apical tension ratio; orange, homogeneous best fit; green, split best fit. Shaded areas, measured mean ± s.d. (mouse, grey; human, blue); arrows, path from reference to best fit. Scale bars = 50um.

**Supplementary Video 1 | Increasing apical pTE tension drives polar TE morphogenesis in the human blastocyst model.** Three-dimensional active-foam simulation of the human split model (165 cells, of which 18 ICM and 15 pTE cells), starting from the best fit (pTE/mTE apical tension ratio 1.17; γpTE-apical = 3.5, γmTE-apical = 3.0) and raising γpTE-apical stepwise to 4.3 (ratio 1.43), all other tensions being kept constant (Supplementary Table 5). Each frame is a mechanical equilibrium; ICM, yellow. pTE cells elongate along their apico-basal axis and the ICM is displaced into the blastocoel (Fig. 4j).

## Methods

### Ethical approval and patient consent

The use of human cryopreserved embryos was approved by the local ethical committee of UZ Brussel, Belgium (BUN1431432022000093) and the Belgian Federal Committee for research on human embryos (AdV093). After informed written consent, human embryos were donated to research from patients who completed their fertility treatment, after 5 years of cryopreservation.

### Human embryo imaging data

Two published sets of human blastocysts imaging data were included in this study Meistermann et al., 2021^64^ and Regin et al., 2023^22^ with the latter originating from a project approved by the Local Ethical Committee of the UZ Brussel (BUN 1432021000526) and the Belgian Federal Committee for research on human embryos (AdV087). Surplus human embryos were donated after patients gave informed consent and a 5-year cryopreservation period was exceeded.

### Time-lapse imaging of human embryos

Vitrified 8-cell stage embryos (3 dpf) were warmed using the Vit Kit-Thaw (Irvine Scientific, 90137-SO) following a stepwise dilution protocol: embryos were passed through a 250 µl droplet of Thawing Solution (TS) pre-warmed to 37°C, then through a room-temperature series of droplets - 50 µl TS, 2 × 25 µl Dilution Solution (DS), and 3 × 25 µl Washing Solution (WS) - using a stripper for transfer between droplets. Warmed embryos were transferred to a droplet of Quinn’s Advantage® medium under paraffin oil (OVOIL, Vitrolife) and cultured in the MIRI TL incubator at 37°C, 5% O2 and 6% CO2, imaged either to the expanded blastocyst stage (BL4, ∼5 dpf) or the fully hatched blastocyst stage (BL6, ∼6 dpf). Embryos were imaged in a MIRI TL time-lapse incubator (Esco Medical, Ballerup, Denmark). Brightfield images were acquired every 10 minutes across 7 focal planes, at a spatial calibration of 0.369 µm/pixel. Image series were exported using the MIRI TL Viewer software (version 1.22.1.0) as individual AVI files per embryo/focal plane; the native acquisition data, including full run metadata, are retained by the instrument in .sqlite format.

### Culture of human embryos for immunofluorescence images

5 days post fertilisation (dpf) (B3) embryos were warmed using the Vit Kit-Thaw kit (90137-SO, Irvine Scientific) following manufacturer’s instructions. Following a 2-hour recovery period in equilibrated 25μl droplets of blastocyst media (83060010, ORIGIO® Sequential Blast™, with phenol red), covered in OVOIL^TM^ (10174, VitroLife) at 37 °C, 5% O2 and 6% CO2, the zona pellucida was artificially removed using an acidic Tyrode’s solution (T1788, Sigma-Aldrich). Embryos were allowed to recover for 2 additional hours in the afore-described conditions. Only embryos that resumed their development after cryopreservation and zona pellucida removal were used in experiments. Embryos were next cultured in 25 μl droplet blastocyst media, covered in OVOIL^TM^, for 24 hours at 37 °C, 5% O2 and 6 CO2 in a MIRI® time-lapse incubator (ESCO) or a G185 flat-bed incubator (KSystems, CooperSurgical) for 24 hours.

### Mouse lines and embryo generation

All animals used for blastocyst flushing (except for CN03 experiments) were maintained at and experiments were approved by the IMP/IMBA animal house in accordance with the (national and international) guidelines of the institution. The embryos included were obtained from natural matings of mice with CD1 background (Charles River). Females and males were used from 9 weeks of age. Depending on the experiment, 3-4 days after plug checking females were sacrificed and the uteri were isolated. Blastocysts were flushed using 500ul of M2 medium (Millipore Sigma, MR-015P-D) per uterine horn. Zona removal was performed by transferring embryos, after a washing step with 1x PBS, into acidic Tyrode’s solution. The reaction was stopped by transferring embryos in 10% BSA solution (in PBS) and zona removal was completed manually. Thereafter, embryos were either used for perturbation experiments or further processed for immunofluorescence stainings, by fixation with 4% PFA for 30 min at room temperature followed by three washes with 1x PBS.

### Culture of pre-implantation mouse embryos

For blebbistatin experiments, mouse embryos were isolated on E3.5. After flushing in M2 medium and Zona Pellucida removal, embryos were washed three times with KSOM advanced medium (Merck, MR-101-D) before transferring them into KSOM (Control) or KSOM medium supplemented with 50uM para-Nitro-Blebbistatin (MedChemExpress, HY-120870). The embryos were cultured in a humidified chamber for 6h at 37°C, 5% CO2 conditions. Embryos were fixed with 4% PFA for 30min, washed three times with 1x PBS and stored in 1x PBS at 4°C until further processing. All CN03 experiments were performed in the lab of Orion D. Weiner. To obtain mouse embryos, CB6F1 mice (BALB/cBy x C57BL/6) from Jackson Laboratories, were super ovulated. Mouse embryos were isolated on E1.5 in M2 medium and directly transferred into KSOM (Control) or KSOM medium supplemented with 1mg/ml CN03 (Cytoskeleton, CN03-A). The embryos were cultured in a humidified chamber for 60h at 37°C, 5% CO2. Embryos were fixed with 4% PFA for 30min, washed three times with 1x PBS and stored in 1x PBS at 4°C until further processing.

### Extended culture of mouse embryos

For extended culture, mouse embryos were flushed at E4.5 and cultured in Advanced IVC1 media as described previously^12,23^ with some modifications: CMRL media (Thermo Fisher Scientific, 21530027), 1x Penicillin-Streptomycin (Sigma-Aldrich, P0781), 1mM Sodium Pyruvate (Sigma-Aldrich, S8636), 1x N2 supplement (Thermo Fisher Scientific, 17502048), and 1XB27 supplement (Thermo Fisher Scientific, 17504044), 1x GlutaMAX (Thermo Fisher Scientific, 35050038), 1x essential amino acids (Thermo Fisher Scientific, 11-130-051), 1x non-essential amino acids (Thermo Fisher Scientific, 11140050), 1.8mM glucose (Thermo Fisher Scientific, A2494001), 30% FBS (Sigma Aldrich, F7524) and 1ug/ml Fibronectin (Sigma Aldrich, 341631). Embryos were placed in 10ul drops of advanced IVC1 (control) or supplemented with 50uM para-Nitro-Blebbistatin (Blebb, MedChemExpress, HY-120870) and cultured for 48h. Media were exchanged after 24h. Samples were thereafter fixed with 4% PFA for 30min, washed three times with 1x PBS and stored in 1x PBS at 4°C until further processing.

### Isolation of peri- and post-implantation mouse embryos

To isolate mouse embryos at E5.0 or E5.5 CD1 mice were naturally mated as described above and animals were sacrificed at the respective timepoint. Uteri were isolated and placed in prewarmed M2 media. Mouse embryos were manually dissected from uterine tissues, washed three times with 1x PBS and fixed with 4% PFA at 4°C overnight. Then mouse embryos were washed three times with 1x PBS and stored in 1x PBS at 4°C until further processing.

### Naïve human pluripotent stem cell culture

The naïve human pluripotent stem cell line dox-Gata6 H9 was used for human blastoid experiments. The cell line was kindly provided by the lab of Y. Takashima and characterised in (Kagawa et al., 2022)^30^ (referred to as naïve wildtype H9). Naïve hPSCs were routinely cultured as described in Heidari Khoei et al., 2023^31^ with one modification. Cells were routinely cultured with 1x Penicillin–Streptomycin (Sigma-Aldrich, P0781).

### Human blastoid formation

The formation of human blastoids was performed according to Kagawa et al., 2022^30^ and Heidari Khoei et al., 2023^31^ with some modifications: For blastoid formation a concentration of 12.5×10^5^ naïve hPSCs/ml were seeded per 200um microwell chip. Furthermore, after using PALLY medium between 0-48h, the medium was changed to N2B27 only until blastoid formation was completed after 96h (Day 4). For cell number experiments, a seeding density of 12.5×10^5^,15×10^5^, 23×10^5^ and 28.5×10^5^ naïve hPSCs/ml were seeded per 200um microwell chip. Generally, blastoids obtain a wide range of ICM:TE proportions within a single replicate. For chemical perturbation experiments, blastoids were cultured in N2B27 supplemented with 20uM Y-27632 (MedChem Express, HY-10583) between 72h-96h.

### Extended suspension culture of human blastoids

The extended-culture medium consisted of CMRL media (Thermo Fisher Scientific, 21530027) supplemented with 10% embryonic stem cell-tested FBS (Sigma Aldrich, F7524), 1x GlutaMAX (Thermo Fisher Scientific, 35050061, 1x Penicillin-Streptomycin (Sigma-Aldrich, P0781), 1mM Sodium Pyruvate (Sigma-Aldrich, S8636), 1x N2 supplement (Thermo Fisher Scientific, 17502048), and 1x B27 supplement (Thermo Fisher Scientific, 17504044). Immediately before use, the medium was supplemented with 10 nM β-estradiol (Sigma-Aldrich, E8875 or E2758) and 1 µM progesterone (Sigma-Aldrich, PHR1589). 100ul of extended culture media were transferred into each well of a 96-well ultra-low attachment plate and equilibrated for 2h at 37°C and 5% CO_2_. For chemical perturbation experiments, extended culture media were supplemented with 50uM para-Nitro-Blebbistatin (MedChemExpress, HY-120870). Day 4 human blastoids displaying appropriate morphology were selected under a stereomicroscope in a sterile environment and transferred through an intermediate well containing pre-equilibrated extended-culture medium. Single D4 blastoids were transferred into the ultra-low attachment plate and maintained in a humidified incubator at 37°C and 5% CO_2_ for 24h before further processing. For chemical perturbation experiments, extended culture media were supplemented with 50uM para-Nitro-Blebbistatin (MedChemExpress, HY-120870) for 24h.

### Immunofluorescence analysis of human blastoids and mouse embryos

Mouse embryos and human blastoids were fixed with 4% PFA in PBS for 30 minutes at room temperature. After three washing steps with PBS, samples were permeabilised with 0.3% Triton X-100 in 1x PBS, filtered, (PBS-T) for 30 minutes at room temperature. Next, filtered blocking solution, 5% BSA with 2% Donkey Serum (Szabo Scandic, GTX73205-10) in 0.1% PBS-T was added to the samples for at least 1h. Primary antibodies were diluted in blocking solution according to Table S1 (see below) and added to the samples overnight at 4°C. Next day, samples were washed 3x with 0.1% PBS-T for 15 min. Secondary antibodies together with Hoechst or Phalloidin were diluted in blocking solution and added to the samples for 1h at room temperature. Samples were washed 3x with 0.1% PBS-T for 15 min before transferring them to a 96-well glass bottom plate (Cellvis, P96-1.5H-N) imaging dish. Samples were imaged in 1x PBS.

### Immunofluorescence analysis of human blastocysts

After 24 hours of culture, human embryos were fixed in 4% PFA in PBS (J61899.AK, Thermo Scientific Chemicals) for 10 min. After fixation, embryos were washed in 2% BSA (A2153, Sigma-Alrich) in PBS (10010023, Gibco^TM^) for 5 min and were further permeabilised in 0.3% Triton^TM^ X-100 (Sigma-Aldrich) in PBS for 30 min at room temperature, with agitation. To decrease non-specific antibody binding, embryos were transferred to 2% donkey serum-2% BSA in PBS buffer for blocking incubation for 1 hour at room temperature. Embryos were then incubated in the primary antibody, diluted in 2% donkey serum-2% BSA in 0.1% PBS-T overnight, at 4 °C. Upon overnight incubation, embryos were washed in 2%BSA-PBS (3 ✕ 10 min) and were then incubated in the secondary antibody or F-actin Phalloidin probe (R37110, Invitrogen^TM^), diluted in 2% donkey serum-2% BSA in PBS for 1 hour. From this step forward, embryos were incubated in the dark, at room temperature with agitation. For nuclear staining, embryos were further incubated in Hoechst 33342 (H3570, Invitrogen^TM^), diluted in 2% donkey serum-2% BSA in PBS in for 20 min. Finally, embryos were washed in 2%BSA in PBS (3 ✕ 5 min) and transferred to 10 μl droplets of 2% BSA in PBS on ibidi μ-slide 8-well (80826) for imaging. Embryos were visualised for fluorescence using a confocal microscope (LSM800 equipped with Airyscan, ZEISS). For whole embryo visualisation, in order to reconstruct the 3D structure of the embryo, z-stack scans were employed. Z-stacks were processed with the Zen-Blue software (ZEISS) and image sequences were exported and analysed for cell counts with Fiji/Image J Suite, including the number of nuclei.

**Table S1.** Antibodies used in this study.

| **Target** | **Company** | **Catalogue number** | **Working dilution** |
|---|---|---|---|
| Primary antibodies |  |  |  |
| Nanog | Abcam | ab80892 | 1:300 |
| NANOG | Abcam | Ab109250 | 1:300 |
| CDX2 | Emergo Europe/BioGenex | MU392A-5UC | 1:100 |
| GATA4 | Invitrogen | 14-9980-82 | 1:500 |
| pNMYIIA | Cell Signaling | 5026S | 1:200 |
| NMYIIB | Cell Signaling | 3404S | 1:200 |
| aCatenin | Sigma Aldrich | C2081 | 1:500 |
| bCatenin | Cell Signaling | 8480 | 1:200 |
| E-Cadherin | BD Biosciences | 610182 | 1:200 |
| GATA3 | Invitrogen | 14-9966-82 | 1:100 |
| pERM | Cell Signaling | 3726S | 1:50 |
| a-18 |  |  | 1:100 |
| Secondary antibodies |  |  |  |
| Hoechst-33342 | Life Technologies | H3570 | 1:300 |
| Donkey-anti rabbit Alexa Fluor<sup>TM</sup> 488 | Invitrogen | A21206 | 1:300 |
| Donkey-anti mouse Alexa Fluor<sup>TM</sup> 568 | Invitrogen | A10037 | 1:300 |
| Donkey anti- rat Alexa Fluor<sup>TM</sup> 647 | Invitrogen | A48272 | 1:300 |
| Donkey anti-rabbit Alexa Fluor<sup>TM</sup> 647 | Invitrogen | A-31573 | 1:300 |
| Donkey anti-Rat Alexa Fluor<sup>TM</sup> 594 | Invitrogen | A-21209 | 1:200 |
| WGA Alexa Fluor<sup>TM</sup>488 | Invitrogen | W11261 | 1:1.000 |
| Phalloidin Alexa Fluor 488 | Abcam | ab176753 | 1:1.000 |
| Phalloidin Alexa Fluor 594 | Abcam | ab176757 | 1:1.000 |
| Phalloidin Alexa Fluor 647 | Abcam | ab176759 | 1:1.000 |

### Microscopy

The imaging data of whole human blastoids and mouse embryos for intensity quantifications were acquired using an Olympus IX83 inverted microscope with a Yokogawa W1 spinning disk, a Hamamatsu Orca Fusion CMOS Camera operated with a CellSense software. The same acquisition settings were used across all samples with a step step-size of 0.5um to 1um. For cell number experiments, data was also acquired on an Olympus IX83 microscope with Yokogawa W1 spinning disk microscope with an Hamamatsu Orca Flash 4.0 camera and CellSense software at 1um step size. On both microscopes a 40x/0.75 (Air) WD 0.5mm Objective was used.

Human embryos were visualised for fluorescence using a confocal microscope (LSM800 equipped with Airyscan, ZEISS). For whole embryo visualisation, in order to reconstruct the 3D structure of the embryo, z-stack scans were employed. Z-stacks were processed with the Zen-Blue software (ZEISS).

### Micropipette aspiration of day 4 human blastoids

Micropipette aspiration of day 4 human blastoids was performed as previously described with some modification^40^. To immobilise blastoids during measurements, a 20μl drop of 3% methylcellulose (Sigma-Aldrich, M6385) was placed to form a thin layer on a 50 mm glass-bottom dish (Mattek, P50G-1.5-14-F), which was subsequently covered with a drop of N2B27 medium. Blastoids were mounted on the methylcellulose layer and imaged using a Leica Stellaris 5 confocal microscope equipped with an HC PL APO 20x/0.75 CS2 objective. A blunt-ended glass micropipette with an inner diameter of 40μm, bent at a 30° angle 1000μm away from the tip (Sunlight Medical Sciences, RSP-40Z-30L) was connected to a Microfluidic Flow Control system (Fluigent), with a medium-filled height-controlled reservoir placed in between. To calibrate the pressure control, debris from mechanically dissociated blastoids was aspirated to visualise the flow by applying negative pressure of 200 Pa, and the height of the reservoir was then adjusted until a no-flow state was achieved. The micropipette was placed either at the mural or polar Trophectoderm pole of a human blastoid using a TransferMan 4r micromanipulator (Eppendorf). Negative pressure was stepwise increased to aspirate the tissue until it formed a hemisphere with a radius matching that of the micropipette. The pressure value at this point (PC) was documented together with the time-lapse recordings of the measured blastoids. After the measurements were completed on both poles, an image of the whole blastoid was obtained. The radii of the blastoids (RB) were analysed in FIJI by manually drawing a circle around the trophectoderm cyst of each blastoid. To calculate the tissue surface tension of the polar and mural TE tissues, we used the Young–Laplace Law: γ = PC/[2(1/Rp - 1/RB)], where γ is the surface tension of the aspirated tissue and Rp is the radius of the micropipette. Blastoids were excluded from the analysis if the polar TE tissue did not form a symmetric hemisphere.

### Time lapse imaging of mouse blastocysts

Live imaging of developing mouse embryos was performed on an Olympus IX83 inverted microscope with a Yokogawa W1 spinning disk, a Hamamatsu Orca Fusion CMOS Camera operated with a CellSense software using a 20x/0.8 (Air) WD 0.6mm objective. Samples were cultured in 200ul KSOM advanced medium (Merck, MR-101-D) in a well of a 96-well glass bottom plate (Cellvis, P96-1.5H-N) at 5% CO2, 20% O2 at 37°C. Z-Stacks of 120um were taken every 20 min. with a step size of 2um.

### Data processing

Fluorescent imaging data was analysed in FIJI software (version 2.14.0/1.54f) or Bitplane Imaris (versions 9.9.0, 10.1, 11.0) software.

### Diameter and roundness of blastocysts/blastoids

The diameter of mouse and human blastocysts or human blastoids was determined in FIJI based on Maximum Intensity Projections of the structures. Using the freehand selection tool the area and roundness of the structure was measured in the software. The diameter was calculated as followed: Diameter (um) = 2*√(Area/*π*). To accurately assess the roundness of the embryos or blastoids we excluded all structures that exhibited any signs of deformations from handling or were deformed due a preceding hatching event.

### Curvature measurements of TE cysts

To assess the curvature of mouse and human TE cysts, maximum intensity projections of the structures were created in FIJI. Using the freehand selection tool the shape of the pTE or mTE was approximated and a circle was fit on the line. The perimeter of the circle was extracted, and the curvature was calculated (curvature = 1/perimeter). The curvature ratios were calculated as follows: Ratio = curvature pTE/curvature mTE.

### Volume measurements blastocoel and ICM

For approximating the volumes of the blastocoel volume of the three models and the ICM of human blastocysts and blastoids, the circumference of the respective compartment at the equatorial planes was assessed, using the free hand tool in FIJI. From that data, the diameter and area were calculated in the software and the respective volumes were calculated as if the tissues are spherical: Volume = 4/3 * *π* * r^3^. The volume of the mouse ICM was calculated by the following steps: First the “positive ICM Volume” was determined. Therefore, the diameter and consequently the radius was measured where the ICM is most distant from the polar TE using the line tool. Next, the height of the ICM (height_total_) from the centre of the line to the base of the curvature of the ICM was measured (height_total_). Assuming that the ICM is symmetric, the “positive ICM Volume” was calculated from these values (Volume = 2/3 * *π* * radius^2^ * total height). If the ICM obtained a negative curvature it was considered in a second step. There at the centre of the ICM a line was drawn from the base to the top of the ICM curvature (height_cavity_). With the information of the radius together with the height_cavity_ the “negative ICM volume” was calculated (Volume = 2/3 * *π* * radius^2^ * total height) and subtracted from the “positive ICM Volume”.

### ICM curvature and ICM-Interface ratio measurements

The interface_ICM-Cavity_ was measured in FIJI by first tracing the outline of the interface with the Line Tool onto which a circle was fitted. The perimeter was extracted, and a positive curvature was calculated (Curvature = 1/ICM radius), while a negative curvature was calculated (Curvature = - 1/perimeter). To calculate the interface ratio, the length of the interface_ICM-Cavity_ and interface_pTE-ICM_ was measured with the freehand Line Tool and the ratio was calculated as followed: Ratio = interface_ICM-Cavity_/interface_ICM-pTE_.

### Intensity ratio measurements at cell surfaces

For all intensity measurements, the free hand line tool in FIJI (spline line size 3) was used. Cortical enrichment of actomyosin (F-Actin, NMYIIB, pNMYIIA) was measured at equatorial planes of two adjacent ICM or pTE cells. Therefore, a line was drawn along the cell-cell interfaces and the contact-free surfaces of both cells. The mean intensity values were exported and further processed in Excel. There the mean intensity value of the cell-cell interface that is shared by both cells was divided by the sum of the mean intensities of the contact-free surfaces of both cells. Furthermore, to compare the intensity values between apical and basal surfaces of TE cells (apical/basal intensity ratio), a line was drawn along the apical and basal surfaces at the equatorial plane of individual TE cells. The mean intensity values were exported and further processed in Excel and the mean intensity of the apical surface was divided by the mean intensity of the basal surface. To compare the expression patterns of apical and basal surfaces of the polar and mural TE, the mean intensity values were measured at one polar and one mural cell on the same z-plane. All mean intensity values were normalised to the intensity values of the apical pTE surface.

### Intensity ratio measurements at bicellular TE junctions

To quantify the intensity values of proteins that are expressed at bicellular junctions of the TE tissues, a maximum intensity projection of the whole embryo structure was generated in FIJI. Using the free hand line tool (spline line size 3) a line was drawn along a junction, and the mean intensity value was extracted. A minimum of 5 junctions per pTE and mTE tissue of individual TE cysts were analysed. The polar and mural TE were defined based on localisation. If the two TE cells that formed the junction had direct contact with the ICM, they were considered a pTE cell. The mean intensity values were exported and further processed in Excel to calculate the intensity ratio between the junctions of the mTE and the pTE tissues.

### ICM-TE, pTE-pTE and ICM-ICM contact angle measurements

The equatorial or most representative plane of the ICM was used to measure the angle that is enclosed between the inner cells and the TE (ICM-TE angle). Measurements were performed using the angle tool in FIJI. For each structure (embryo or blastoid) both enclosed angles were measured if possible. The ICM-ICM angle was measured between two ICM cells at the cavity interface and the pTE-pTE angle was measured on the apical side of two pTE cells using the Angle Tool in FIJI.

### Aspect ratio measurements of TE cells

For aspect ratio measurement of individual cells, blastocysts or blastoids stained for F-Actin or E-Cadherin. The analysis was performed in FIJI. The aspect ratio of cells was assessed by measuring the long and short axis at the cell’s equatorial plane using the straight-line tool. Values were calculated in the programme and used for further analysis. Aspect ratio was calculated as the height/width of the cell.

### Mean distance of neighbouring TE cells

The spot function in Imaris was used to manually annotate nuclei of the mural and polar TE in the model systems. The annotation was performed based on localisation of the TE (polar TE = direct contact with the ICM, mural TE = no contact with the ICM), not based on marker expression. The average distance of the 3 nearest neighbours, calculated in the Imaris software, was used for further analysis.

### Cell number counting

Human and mouse embryos or human blastoids stained for lineage specific transcription factors (Trophectoderm, Epiblast and Primitive Endoderm/Hypoblast) and used for the quantification of cell populations. The spot function in Imaris was used to automatically detect nuclei in the channel of interest. Undetected nuclei or wrong annotations were manually corrected. The Epiblast and Primitive Endoderm/Hypoblast populations were summarised as ICM tissue unless specified otherwise.

### Three-dimensional active-foam model of the blastocyst

Blastocyst shapes were simulated with a three-dimensional active-foam model^27,39,36^, in which every cell and the blastocoel is a pressurized region bounded by interfaces that each carry a surface tension of actomyosin origin. Tensions are uniform and isotropic along each interface; membrane tension and the direct adhesive contribution are neglected. Cell and blastocoel volumes are conserved and viscous dissipation is neglected, so that each simulated shape is the mechanical equilibrium obtained by minimizing the total interfacial energy E = Σ γ_lm_A_lm_ over all interfaces {l,m} at fixed region volumes. Pressures are computed as Lagrange multipliers by a projection method, and vertex positions are relaxed with a Hestenes–Stiefel conjugate-gradient scheme on a non-manifold multimaterial triangular mesh that is adaptively remeshed and allowed to undergo topological transitions. No constraint is imposed on the shape of cell–cell boundaries, so interfaces are free to curve, as required to capture the curvature of the ICM–blastocoel interface and of the TE cyst.

### Model set-up, constraints and normalization

Each simulated blastocyst comprised an external medium, the blastocoel and individual ICM and TE cells; in the split model, the TE cells contacting the ICM (14 in mouse, 15 in human, as measured) formed the pTE and the remaining TE cells the mTE. Cell numbers were set to measured values (90 cells including 22 ICM cells in mouse; 165 including 18 in human; Fig. 1l, Extended Data Fig. 2a–c), all cells had the same volume, and the blastocoel volume was set from the measured ICM:blastocoel volume ratio (≈1:8 in mouse, ≈1:32 in human; Extended Data Fig. 2f). Contacts absent from blastocysts (ICM–medium and, in the split model, mTE–ICM) were suppressed by a large exclusion tension. All tensions are expressed relative to the basal TE (TE–blastocoel) tension, γ_TE-basal_ = 1. Measured contact angles were converted into tension ratios through the Young–Dupré balance: the apical TE–TE angle (apical pTE–pTE angle, Extended Data Fig. 4j, applied to all TE junctions) fixes γ_TE-TE_/γ_TE-apical_; the ICM–ICM angle at the blastocoel interface (Fig. 2b) fixes γ_ICM-ICM_/γ_ICM_; and the ICM–TE angle (Fig. 1f) ties the TE–ICM tension to the others through cos θ_ICM-TE_ = (γ_TE-ICM_² − γ_TE-basal_² − γ_ICM_²)/(2γ_TE-basal_γ_ICM_). Two independent parameters remain: γ_TE-apical_ and the ICM–blastocoel tension γ_ICM_. Simulations start from reference embryos (red markers in Fig. 3 and Extended Data Fig. 7) in which γ_TE-apical_ = γ_ICM_ = γ_TE-basal_ = 1 and only the TE–ICM and cell–cell tensions are set by the measured contact angles (Supplementary Tables 1, 2).

### Parameter fits

For each species, γ_TE-apical_ and γ_ICM_ were scanned over a two-dimensional grid (Extended Data Fig. 7d,e), adapting the contact tensions to the measured contact angles (Supplementary Note), and simulated shapes were compared with three descriptors not used as constraints: TE cyst roundness, ICM curvature and ICM interface ratio. One-dimensional cuts were computed along γ_ICM_ at the best-fit γ_TE-apical_ (1.0 in mouse, 3.0 in human; Fig. 3d,e; Extended Data Fig. 7f,i) and along γ_TE-apical_ at γ_ICM_ = 1 (Extended Data Fig. 7f–i). Best fits were γ_TE-apical_ = 1.0, γ_ICM_ = 0.9 (mouse) and γ_TE-apical_ = 3.0, γ_ICM_ = 1.55 (human). In the split model, pTE–pTE junctions were set weaker than mTE–mTE junctions, the pTE–mTE contact tension was kept just above the difference between pTE and mTE tensions to prevent their separation, and the apical pTE, basal pTE and basal mTE tensions were scanned separately around the homogeneous best fits (Extended Data Fig. 7j–l). The ICM interface ratio responded chiefly to the apical pTE/mTE tension ratio; best fits were obtained for ratios of 0.8 (mouse: γ_pTE-apical_ = 0.8, γ_mTE-apical_ = 1.0) and 1.17 (human: γ_pTE-apical_ = 3.5, γ_mTE-apical_ = 3.0). Blastocoel expansion was simulated by varying the blastocoel volume at the mouse best-fit tensions (Extended Data Fig. 7a–c), and pTE morphogenesis by raising the human ratio to 1.3 and 1.43 (Fig. 4j). Shape descriptors were computed on mid-plane sections of simulated embryos as on experimental images. Complete parameter sets are given in Supplementary Tables 1–5.

### Statistics and reproducibility

The sample size of blastoids and embryos were not determined prior by any statistical methods. For each experiment, the number of biological replicates (n) and experimental replicates (N) as well as the statistical tests used are indicated in the figure legends of each figure. The statistical analysis and plots were produced using GraphPad Prism version 10.1.2. and 10.6.1. and corresponding P values were reported in the figures.

