## Supplementary data_Theory for "Tissue mechanics shapes and times species-specific blastocyst morphogenesis"

##### This file contains:

- Supplementary Note: three-dimensional active-foam model of the mammalian blastocyst
- Supplementary Tables 1–6
- Supplementary References

### Supplementary Note

Three-dimensional active-foam model of the mammalian blastocyst

In this Supplementary Note we describe the physical model, its numerical implementation, and the specific assumptions, geometric inputs and parameter values used to simulate mouse and human blastocyst shapes. The theoretical framework follows the 3D active foam (or “active surface”) description of early embryos introduced in (33, 37) and further developed in (27, 34); here we recall its key ingredients and then detail the choices specific to the present study.

**5 Shape descriptors** **8**

**6 Parameter tables** **9**

#### 1 Physical model

##### 1.1 Hypotheses

We assume that the shape of the blastocyst tissues is controlled primarily by cortical surface tensions, as established for other pre-implantation embryos (26, 33, 37, 64). These tensions originate from actomyosin cortical contractility and are treated as homogeneous and isotropic along each cell–cell and cell–medium interface. The contribution of plasma-membrane tension is generically lower by an order of magnitude (37, 65), and the direct (negative) contribution of adhesion molecules to the interfacial tension is negligible for the cell types considered (37, 66). An assembly of cells is therefore treated as an heterogeneous *foam*-like structure, in which every interface may carry a distinct surface tension that is actively set by the adjacent cell(s).

Two further hypotheses are made. First, the evolution of cell shapes is assumed *quasi-static*, i.e. viscous dissipation is neglected: the cortical viscous relaxation time (minutes (67, 68)) is much shorter than the timescale of blastocyst morphogenesis (hours). Each observed shape is therefore a mechanical equilibrium of the foam for a given set of surface tensions and volumes. Second, cells (and the blastocoel) are assumed to *conserve their volume* on the timescale of a simulation; volumes are imposed as constraints and set from experimental measurements (Section 3.2).

#### 1.2 Force balance at interfaces and junctions

At mechanical equilibrium, every interface obeys the Young–Laplace law and every cell–cell junction (triple line) obeys the Young–Dupré law. For a representative contact between two regions 1 and 2 (which may be two cells, as in the doublet of Fig. 3b, or a cell and the blastocoel), with cell–medium tensions $\gamma_{\mathrm{cm1}}$, $\gamma_{\mathrm{cm2}}$ and contact tension $\gamma_{\mathrm{cc}}$, force balance is summarised by

- Laplace's law in each region, $p_i = 2\gamma_{\mathrm{cmi}}/R_i$, relating the pressure jump across an interface to its tension and mean curvature radius $R_i$;
- Laplace's law at the contact, $p_1 - p_2 = 2\gamma_{\mathrm{cc}}/R_c$;
- the Young–Dupré (tension) balance at the junction line, $\vec{\gamma}_{\mathrm{cm1}} + \vec{\gamma}_{\mathrm{cm2}} + \vec{\gamma}_{\mathrm{cc}} = \vec{0}$.

Projecting the Young–Dupré balance yields the external contact angle $\theta_e$ as a function of the three tensions,

$$\cos\theta_e = \frac{\gamma_{\mathrm{cc}}^2 - \gamma_{\mathrm{cm1}}^2 - \gamma_{\mathrm{cm2}}^2}{2\,\gamma_{\mathrm{cm1}}\gamma_{\mathrm{cm2}}}\,. \tag{S1}$$

For a symmetric contact ($\gamma_{\mathrm{cm1}} = \gamma_{\mathrm{cm2}} = \gamma_{\mathrm{cm}}$) this reduces to

$$\cos\frac{\theta_e}{2} = \frac{\gamma_{\mathrm{cc}}}{2\gamma_{\mathrm{cm}}}\,. \tag{S2}$$

Equations S1–S2 are central to the present work: they allow an experimentally measured contact angle to be converted into a constraint on the ratio of the corresponding surface tensions (Section 3.3). These relations hold at any interface and junction of the foam and are therefore applied directly to the multicellular blastocyst.

### 2 Numerical implementation

#### 2.1 Surface energy and Lagrangian for $N$ regions

The blastocyst is represented by $N$ deformable regions (individual cells and the blastocoel) immersed in an external medium (region 0), discretised on a non-manifold triangular mesh. The mechanical state is obtained by the constrained minimisation of the total interfacial energy

$$\mathcal{E} = \sum_{\mathrm{pair}\,\{lm\}\in[\![0,N]\!]^2} \gamma_{lm}\, A_{lm}\,, \tag{S3}$$

where $\gamma_{lm}$ and $A_{lm}$ are the surface tension and the area of the interface between regions $l$ and $m$ (with 0 the external medium), subject to the conservation of the target volume $V_l^0$ of every region $l \in [\![1, N]\!]$. This is enforced through the Lagrangian

$$\mathcal{L} = \mathcal{E} - \sum_{\mathrm{region}\, l\in[\![1,N]\!]} p_l\,(V_l - V_l^0)\,, \tag{S4}$$

in which the Lagrange multipliers $p_l$ are the region (cell/blastocoel) pressures. Interfacial areas and volumes are expressed as sums over the mesh triangles, so that the force on a mesh vertex $\mathbf{x}$ reads

$$\mathbf{f}(\mathbf{x}) = -\frac{\partial \mathcal{L}}{\partial \mathbf{x}} = -\sum_{\text{pair}\,\{lm\}} \frac{\gamma_{lm}}{2} \sum_{t\in\{lm\}\,|\,\mathbf{x}\in t} \mathbf{n}_t \times (\mathbf{x}_t^1 - \mathbf{x}_t^0) + \sum_{\text{region}\,l} p_l \sum_{t\in l\,|\,\mathbf{x}\in t} \frac{1}{6}\,\mathbf{x}_t^0 \times \mathbf{x}_t^1\,, \tag{S5}$$

where $\mathbf{n}_t$ is the outward normal of triangle $t$ and $\mathbf{x}_t^{0,1}$ its two other vertices.

#### 2.2 Constrained optimisation: projection method and conjugate gradient

Mechanical equilibrium is reached when $\mathbf{f}(\mathbf{x}) = \mathbf{0}$ for every vertex while $V_l = V_l^0$ for every region. The pressures $\{p_l\}$ enforcing volume conservation are obtained by a *projection method*: at each step the vertex forces are projected onto the subspace orthogonal to volume variations, which yields a linear system $\underline{\underline{\boldsymbol{A}}}\,\mathbf{p} = \mathbf{b}$ with

$$A_{lm} = \sum_k \left( \frac{\partial V_m}{\partial \mathbf{x}_k} \cdot \frac{\partial V_l}{\partial \mathbf{x}_k} \right), \qquad b_l = \sum_k \left( \frac{\partial \mathcal{E}}{\partial \mathbf{x}_k} \cdot \frac{\partial V_l}{\partial \mathbf{x}_k} \right), \tag{S6}$$

where $\underline{\underline{\boldsymbol{A}}}$ is symmetric positive-definite. The vertex positions are then relaxed towards equilibrium with a Hestenes–Stiefel nonlinear conjugate-gradient scheme (69, 70), the pressures being recomputed at every iteration.

#### 2.3 Multimaterial mesh, remeshing and topological transitions

The optimisation is carried out on a non-manifold multimaterial mesh (71): each interface separating regions $i$ and $j$ is tracked by an integer label $(i, j)$ stored on its triangles. To preserve numerical accuracy the mesh is adaptively remeshed (the number of vertices, edges and faces may vary) and is allowed to undergo topological transitions — T1 (neighbour exchange), T2 (region collapse) and merging (formation of a new contact). In contrast to classical vertex models, no prior constraint is imposed on the shape of cell–cell boundaries: interfaces are free to be curved, their accuracy being limited only by the mesh resolution. This is essential for the present study, in which the curvature of the ICM–blastocoel interface and of the TE cyst are key readouts.

### 3 Blastocyst model set-up

#### 3.1 Regions, tissue identities and notation

The mid-stage blastocyst is modelled by the following regions:

- the **external medium** (label 0);
- the **blastocoel** (label 1), treated as a single pressurised region with its own volume constraint and interfacial tensions with the surrounding tissues;
- the **inner cell mass** (ICM), a cluster of cells contacting the blastocoel on one side and the polar TE on the other;
- the **trophectoderm** (TE), the epithelial shell enclosing the blastocoel.

In the split simulations (Section 4.2) the TE is further partitioned into the **polar TE** (pTE), defined as the TE cells in contact with the ICM, and the **mural TE** (mTE), i.e. the remaining TE cells (Fig. 3a,h of the main text).

**Notation.** In the homogeneous-TE model, $\gamma_{\text{TE-apical}}$ and $\gamma_{\text{TE-basal}}$ denote the apical (TE–medium) and basal (TE–blastocoel) tensions of the TE, $\gamma_{\text{ICM}}$ the tension of the ICM–blastocoel interface, $\gamma_{\text{TE-ICM}}$ the TE–ICM contact tension, and $\gamma_{\text{TE-TE}}$ and $\gamma_{\text{ICM-ICM}}$ the lateral (cell–cell) tensions. In the split model, the apical tensions become $\gamma_{\text{pTE-apical}}$ and $\gamma_{\text{mTE-apical}}$ and the basal (blastocoel-facing) tensions $\gamma_{\text{pTE-basal}}$ and $\gamma_{\text{mTE-basal}}$; the pTE–ICM contact tension remains $\gamma_{\text{TE-ICM}}$, and the lateral tensions are $\gamma_{\text{pTE-pTE}}$, $\gamma_{\text{mTE-mTE}}$ and $\gamma_{\text{pTE-mTE}}$.

Contacts absent from real blastocysts (the ICM touching the external medium or, once the TE is split, the mTE touching the ICM) are suppressed by assigning a large exclusion tension ($\gamma = 6.0$) to the corresponding interface, which penalises its formation without otherwise affecting the equilibrium shape.

#### 3.2 Geometric inputs from experiments

All extensive quantities are fixed from the measurements reported in the main text, so that only tension ratios remain to be determined:

- **Cell numbers.** 90 cells including 22 ICM cells (mouse) and 165 cells including 18 ICM cells (human) (Fig. 1l; Extended Data Fig. 2a–c).

- **Cell volume.** A common cell volume $V_{\text{cell}} = 0.005$ (simulation units) is used for all cells.

- **Blastocoel volume.** The blastocoel volume is set from the measured ICM:blastocoel volume ratio ($\approx$ 1:8 in mouse, $\approx$ 1:32 in human; Extended Data Fig. 2f), giving $V_{\text{blastocoel}} = 0.88$ (mouse) and $V_{\text{blastocoel}} = 2.88$ (human).

- **Polar TE count.** In split simulations, the TE cells in contact with the ICM are assigned to the pTE: 14 (mouse) and 15 (human), as measured.

#### 3.3 Normalisation, contact-angle constraints and free parameters

**Normalisation.** Only tension ratios are physically meaningful. Throughout the main text, the Methods and the tables below, all tensions are expressed in units of the basal TE tension,

$$\gamma_{\text{TE-basal}} \equiv 1 \qquad (\gamma_{\text{mTE-basal}} \equiv 1 \text{ in the split model}), \tag{S7}$$

so that every value in Supplementary Tables 1–5 is a ratio to the basal TE tension. Tensions can be mapped to physical units using the TE tensions measured by micropipette aspiration ($\approx$ 0.5–$1\,\text{nN}\,\mu\text{m}^{-1}$; Fig. 3f).

**Constraints.** The homogeneous-TE model involves six tensions: $\gamma_{\text{TE-apical}}$, $\gamma_{\text{TE-basal}}$, $\gamma_{\text{ICM}}$, $\gamma_{\text{TE-TE}}$, $\gamma_{\text{ICM-ICM}}$ and $\gamma_{\text{TE-ICM}}$. Using the force balance of Section 1.2, measured external angles fix three of them:

- the apical **TE–TE** angle $\theta_{\text{TE}}$ ties the lateral tension to the apical one through Eq. S2, $\gamma_{\text{TE-TE}} = 2\gamma_{\text{TE-apical}} \cos(\theta_{\text{TE}}/2)$, with $\theta_{\text{TE}} \approx 160^\circ$, close to the measured apical pTE–pTE angle ($\approx 155^\circ$; Extended Data Fig. 4j), applied to all TE junctions;

- the **ICM–ICM** angle at the blastocoel interface $\theta_{\text{ICM}}$ ties $\gamma_{\text{ICM-ICM}} = 2\gamma_{\text{ICM}} \cos(\theta_{\text{ICM}}/2)$; the reference embryos use $\theta_{\text{ICM}} = 157.5^\circ$ (mouse) and $154^\circ$ (human), within the measured $141.1 \pm 22.1^\circ$ and $156.8 \pm 17.0^\circ$ (Fig. 2b);

- the **ICM–TE** angle at the ICM–pTE–blastocoel triple line ties the TE–ICM tension to the others through the Young–Dupré balance Eq. S1,

  $$\cos\theta_{\text{ICM-TE}} = \frac{\gamma_{\text{TE-ICM}}^2 - \gamma_{\text{TE-basal}}^2 - \gamma_{\text{ICM}}^2}{2\,\gamma_{\text{TE-basal}}\,\gamma_{\text{ICM}}}\,; \tag{S8}$$

  the reference embryos use $125^\circ$ (mouse) and $89^\circ$ (human), within the measured $122.2 \pm 21.5^\circ$ and $86.8 \pm 20.0^\circ$ (Fig. 1f).

With $\gamma_{\text{TE-basal}} = 1$, **two independent parameters** remain: the apical TE tension $\gamma_{\text{TE-apical}}$ and the ICM tension $\gamma_{\text{ICM}}$; $\gamma_{\text{TE-TE}}$, $\gamma_{\text{ICM-ICM}}$ and $\gamma_{\text{TE-ICM}}$ follow from the relations above.

**Initialisation and reference embryos.** Each simulation starts from a mechanically homogeneous embryo (all tensions equal; Fig. 3c, left) with the measured cell numbers and volumes (Fig. 3c, middle). The contact tensions are then interpolated in 15 steps towards the values imposed by the measured contact angles, ensuring a smooth evolution of the mesh. The resulting *reference embryos* (red markers in Fig. 3 and Extended Data Fig. 7) have $\gamma_{\text{TE-apical}} = \gamma_{\text{ICM}} = \gamma_{\text{TE-basal}} = 1$, only the TE–ICM and cell–cell tensions being set by the contact angles (Fig. 3c, right; Supplementary Tables 1 and 2). Initial and final values are separated by “$\rightarrow$” in the tables; a value in row $i$ and column $j$ is the tension $\gamma_{ij} = \gamma_{ji}$ of the interface between regions $i$ and $j$.

### 4 Fitting strategy and results

#### 4.1 Homogeneous-TE model

$\gamma_{\text{TE-apical}}$ and $\gamma_{\text{ICM}}$ are scanned on a two-dimensional grid (Extended Data Fig. 7d,e), the contact tensions being set by the measured angles (Section 3.3). Each equilibrium shape is compared with three descriptors *not* used as constraints: TE cyst roundness, ICM curvature and ICM interface ratio (Section 5). One-dimensional cuts are shown in Fig. 3d,e and Extended Data Fig. 7f,i, right (varying $\gamma_{\text{ICM}}$ at the best-fit $\gamma_{\text{TE-apical}} = 1.0$ and $3.0$), and in Extended Data Fig. 7f–i (varying $\gamma_{\text{TE-apical}}$ at $\gamma_{\text{ICM}} = 1$); sweep ranges and optima are listed in Supplementary Tables 1 and 2.

- **Mouse.** All three descriptors are reproduced with $\gamma_{\text{TE-apical}} = \gamma_{\text{TE-basal}} = 1$ and $\gamma_{\text{ICM}} = 0.9$ (Fig. 3d; Extended Data Fig. 7f): apical and basal TE tensions are equal and the ICM is weakly tensed. The best fit lies close to the reference embryo, indicating that, in the mouse, the measured contact angles together with uniform free-surface tensions largely suffice to account for the blastocyst shape.

- **Human.** Cyst roundness requires a strong apical TE tension: raising $\gamma_{\text{TE-apical}}$ from 1 to 3 increases roundness from 0.93 to the measured 0.96 (Extended Data Fig. 7i), i.e. an apical-to-basal tension ratio of $\approx 3$ that parallels the apical enrichment of F-actin and pNMYIIA in the human TE (Fig. 2g). At this apical tension, roundness remains in range for all $\gamma_{\text{ICM}}$ (Extended Data Fig. 7i), and the positive ICM curvature is approached only for $\gamma_{\text{ICM}} \approx 1.55$, $\approx 1.7$-fold the mouse value (Fig. 3e). However, the ICM interface ratio remains below one over the whole parameter space (Fig. 3e; Extended Data Fig. 7h): under the contact-angle constraints, a mechanically uniform TE cannot generate the human ICM dome.

**Discontinuity of the ICM curvature.** In the mouse model, the simulated ICM curvature does not vary smoothly with $\gamma_{\text{ICM}}$ but jumps abruptly from negative (concave) to near-zero values at $\gamma_{\text{ICM}} \approx 0.7$ (Fig. 3d). We attribute this discontinuity to a yield-stress behaviour of the ICM cell packing, as generically found in foams (72, 73). Below the threshold, the ICM cells remain trapped in a metastable configuration and the ICM–blastocoel interface stays concave, the stress imposed by the increasing ICM–blastocoel tension being stored elastically in the cell shapes. Once the threshold is exceeded, this stress is released through a rapid avalanche of T1 transitions (neighbour exchanges) that reorganises the ICM into a more compact arrangement with a flatter blastocoel interface. Because the avalanche completes within a single step of the parameter scan, it appears as a jump in the curvature, whereas the more global descriptors (cyst roundness and ICM interface ratio) vary continuously.

#### 4.2 Polar/mural TE split

To resolve the human case, the TE is split into pTE and mTE (Section 3.2; Fig. 3h), with three additional prescriptions: (i) the mTE and the ICM are not allowed to touch, which would render the split meaningless (exclusion tension); (ii) the pTE–mTE contact tension is kept slightly larger than the difference between the apical (or basal) pTE and mTE tensions, which prevents an unphysical unzipping of the two populations while remaining negligible for the overall shape; and (iii) pTE–pTE contacts are taken weaker than mTE–mTE contacts ($\gamma_{\text{mTE-mTE}}/\gamma_{\text{pTE-pTE}} \approx 1.5$ in mouse and 2 in human), an assumption with little effect on the simulated shapes (see below).

**Lateral TE tensions.** The baseline lateral tension follows the apical TE–TE angle ($\approx 160^\circ$): 0.347 in mouse (for $\gamma_{\text{TE-apical}} = 1$) and 1.16 in human. Two admissibility conditions constrain how the polar–mural ratio can be imposed. At the basal junction between two mTE cells, the mTE–mTE–blastocoel triple line exists only if $\gamma_{\text{mTE-mTE}} < 2\gamma_{\text{mTE-basal}} = 2$ (triangle inequality); at the basal junction between two pTE cells, ICM cells cannot intercalate as long as $\gamma_{\text{pTE-pTE}} < 2\gamma_{\text{pTE-basal}}$. In the mouse, the ratio is imposed by raising the mural tension ($\gamma_{\text{pTE-pTE}} = 0.347$, $\gamma_{\text{mTE-mTE}} = 0.52$). In the human, raising the mural tension to $2 \times 1.16 = 2.32$ would violate the first condition; the pTE–pTE tension is therefore lowered instead ($\gamma_{\text{pTE-pTE}} = 0.58$, $\gamma_{\text{mTE-mTE}} = 1.16$), which preserves the ratio but not the absolute values. This choice has little influence on the simulated shapes: the lateral tensions are at least 3-fold smaller than the apical tensions of the human TE; the strongly stretched mTE cells keep a flat basal surface even when $\gamma_{\text{mTE-mTE}} > \gamma_{\text{mTE-basal}}$; and $\gamma_{\text{pTE-pTE}}$ remains far below $2\gamma_{\text{pTE-basal}}$, which excludes ICM intercalation.

This introduces three degrees of freedom: the apical pTE tension and the basal pTE and mTE tensions ($\gamma_{\text{pTE-basal}}$, $\gamma_{\text{mTE-basal}}$). Their effects are scanned separately around the homogeneous optima (Supplementary Tables 3 and 4; Extended Data Fig. 7j). The ICM interface ratio responds chiefly to the **apical pTE/mTE tension ratio** $r = \gamma_{\text{pTE-apical}}/\gamma_{\text{mTE-apical}}$, the other two parameters mainly producing unrealistic shapes when changed substantially.

- **Mouse.** The interface ratio is insensitive to $r$ up to $r \approx 1.2$ and remains within the measured range (Fig. 3j): the mouse shape constrains $r$ from above only, and is compatible with the mural-dominant tension measured previously (39). We retain $r = 0.8$ ($\gamma_{\text{pTE-apical}} = 0.8$, $\gamma_{\text{mTE-apical}} = 1.0$).

- **Human.** The interface ratio is non-monotonic in $r$ (Fig. 3i): it is minimal ($\approx 0.95$) near $r = 1$ and enters the measured range for $r \gtrsim 1.15$, with $r = 1.17$ ($\gamma_{\text{pTE-apical}} = 3.5$, $\gamma_{\text{mTE-apical}} = 3.0$) keeping ICM curvature and cyst roundness within their measured ranges (Extended Data Fig. 7k,l). A second branch, $r \lesssim 0.65$, also yields interface ratios in range, with cyst roundness at the lower edge of the measured distribution (Extended Data Fig. 7l). The human shape thus requires a polar–mural asymmetry of apical tension; its sign is fixed by the aspiration measurements ($\gamma_{\text{pTE}} > \gamma_{\text{mTE}}$; Fig. 3f).

The final parameter sets are collected in Supplementary Table 5.

##### 4.3 Blastocoel expansion

Starting from the mouse optimum, the blastocoel volume is varied from 0.028 to 5.28 at fixed tensions (Extended Data Fig. 7a). The simulation is dimensionalised using the measured mean ICM volume in the mouse ($51{,}361\,\mu m^3$) or human ($70{,}459\,\mu m^3$). All cells in the simulation have equal volume. We can express the total volume of the blastocyst in the simulation as

$$V_{\text{blast}}(\rho) = N_{\text{TE}} V_{\text{cell}} + (1 + \rho) V_{\text{ICM}}, \tag{S9}$$

where the first term is the volume of the trophectoderm, given by the number of TE cells $N_{\text{TE}}$ and the cell volume $V_{\text{cell}}$, and the second term is the volume of both the ICM and the blastocoel, where the latter is given by the blastocoel:ICM volume ratio $\rho$ times the volume of the ICM $V_{\text{ICM}}$. The resulting diameter is then approximated by treating the blastocyst volume as a sphere, so $D = 2R_{\text{blast}}(\rho)$. In the mouse, the measured long axis is about 11% larger than this expected sphere diameter, so we add the same factor as a correction. Taking the assumption that $V_{\text{ICM}}$, $V_{\text{cell}}$, and $N_{\text{TE}}$ are constant, we can then calculate the diameter of the embryo based on the ratio $\rho$ we use in the simulation. This is done because we modify the cavity volume in each step, not the blastocyst volume directly.

Following this change in volume, we reproduce the stretching of the mouse ICM by the expanding blastocoel (Extended Data Fig. 7b), whereas the ICM–TE angle remains constant (Extended Data Fig. 7c). This is expected: the angle is set locally by the tension balance Eq. S8, independently of the blastocoel volume, whereas the interface ratio depends on the global geometry.

##### 4.4 Polar TE morphogenesis

Starting from the human optimum ($r = 1.17$), the apical pTE tension is further increased to $r = 1.3$ and 1.43 ($\gamma_{\text{pTE-apical}} = 3.9$ and 4.3). This deforms the polar region: pTE cells elongate along their apico-basal axis and the ICM is displaced further into the blastocoel (Fig. 4j), in agreement with the elongation and multilayering of the polar TE observed in late human blastocysts and extended-culture blastoids.

##### 4.5 Self-consistency of the contact angles

Because contact angles are fixed locally by Eqs. S2 and S8, each parameter set implies a set of angles that can be compared with measurements (Supplementary Table 6). The ICM–TE and ICM–ICM angles of the reference embryos equal the imposed values, and those of the optima remain within the measured mean $\pm$ s.d. At the homogeneous optima, the apical TE–TE angle is $160^\circ$ (mouse) and $161^\circ$ (human). In the split models, the weaker pTE–pTE contacts imply apical pTE–pTE angles of $\approx 155^\circ$ (mouse) and $\approx 170^\circ$ (human), compared with $\approx 155^\circ$ measured in both species (Extended Data Fig. 4j), with little effect on the simulated shapes (Section 4.2).

#### 5 Shape descriptors

All descriptors are computed on the simulated meshes exactly as on the experimental images (see Methods):

- **TE cyst roundness**: circularity of the TE cyst outline in the mid-plane ($1 =$ circle).
- **ICM interface ratio**: ratio of the ICM–blastocoel to the pTE–ICM interface length; $> 1$ for a dome-shaped (human-like) ICM, $< 1$ for a crescent (mouse-like) ICM.
- **ICM curvature**: signed curvature of the ICM–blastocoel interface (positive when bulging into the blastocoel).

- **ICM–TE and ICM–ICM angles**: external angles at the ICM–pTE–blastocoel triple line and between neighbouring ICM cells at the blastocoel interface.

- **pTE aspect ratio**: apico-basal height over width of pTE cells.

### 6 Parameter tables

Indices label the regions (0 = external medium, 1 = blastocoel); volumes are $V_{\text{cell}} = 0.005$ and $V_{\text{blastocoel}} = 0.88$ (mouse) or 2.88 (human). All tensions are in units of the basal TE tension (Section 3.3). “$a \rightarrow b$”: linear interpolation during initialisation; “$a\,..\,b$”: range scanned in a sweep; 6.0: exclusion tension. In the Exterior row, the TE entries are the apical tensions; in the Blastocoel row, the TE entries are the basal tensions and the ICM entry is $\gamma_{\text{ICM}}$.

**Geometrical constraints (reference embryo)**

| **Regions** | **Exterior** | **Blastocoel** | **TE** | **ICM** |
| --- | --- | --- | --- | --- |
| **Exterior** | N/A | 6.0 | 1.0 | 6.0 |
| **Blastocoel** | 6.0 | N/A | 1.0 | 1.0 |
| **TE** | 1.0 | 1.0 | $1.0 \rightarrow 0.347$ | $1.0 \rightarrow 0.92$ |
| **ICM** | 6.0 | 1.0 | $1.0 \rightarrow 0.92$ | $1.0 \rightarrow 0.39$ |

**Parameter sweep**

| **Regions** | **Exterior** | **Blastocoel** | **TE** | **ICM** |
| --- | --- | --- | --- | --- |
| **Exterior** | N/A | 6.0 | 0.5 .. 2.0 | 6.0 |
| **Blastocoel** | 6.0 | N/A | 1.0 | 0.3 .. 1.7 |
| **TE** | 0.5 .. 2.0 | 1.0 | 0.174 .. 0.695 | 0.817 .. 1.388 |
| **ICM** | 6.0 | 0.3 .. 1.7 | 0.817 .. 1.388 | 0.13 .. 0.736 |

**Optimum**

| **Regions** | **Exterior** | **Blastocoel** | **TE** | **ICM** |
| --- | --- | --- | --- | --- |
| **Exterior** | N/A | 6.0 | 1.0 | 6.0 |
| **Blastocoel** | 6.0 | N/A | 1.0 | 0.9 |
| **TE** | 1.0 | 1.0 | 0.347 | 0.92 |
| **ICM** | 6.0 | 0.9 | 0.92 | 0.39 |

Supplementary Table 1: Homogeneous-TE model, mouse (indices: 0 exterior, 1 blastocoel, 2–23 ICM, 24–91 TE). The geometrical constraints define the reference embryo (red markers); the sweep co-varies the constrained tensions with $\gamma_{\text{TE-apical}}$ and $\gamma_{\text{ICM}}$; the optimum is the best fit (orange markers; Fig. 3d; Extended Data Fig. 7d,f,g).

**Geometrical constraints (reference embryo)**

| **Regions** | **Exterior** | **Blastocoel** | **TE** | **ICM** |
|---|---|---|---|---|
| **Exterior** | N/A | 6.0 | 1.0 | 6.0 |
| **Blastocoel** | 6.0 | N/A | 1.0 | 1.0 |
| **TE** | 1.0 | 1.0 | $1.0 \rightarrow 0.35$ | $1.0 \rightarrow 1.425$ |
| **ICM** | 6.0 | 1.0 | $1.0 \rightarrow 1.425$ | $1.0 \rightarrow 0.45$ |

**Parameter sweep**

| **Regions** | **Exterior** | **Blastocoel** | **TE** | **ICM** |
|---|---|---|---|---|
| **Exterior** | N/A | 6.0 | 1.0 .. 3.5 | 6.0 |
| **Blastocoel** | 6.0 | N/A | 1.0 | 0.3 .. 1.7 |
| **TE** | 1.0 .. 3.5 | 1.0 | 0.347 .. 1.16 | 1.048 .. 1.986 |
| **ICM** | 6.0 | 0.3 .. 1.7 | 1.048 .. 1.986 | 0.104 .. 0.697 |

**Optimum**

| **Regions** | **Exterior** | **Blastocoel** | **TE** | **ICM** |
|---|---|---|---|---|
| **Exterior** | N/A | 6.0 | 3.0 | 6.0 |
| **Blastocoel** | 6.0 | N/A | 1.0 | 1.55 |
| **TE** | 3.0 | 1.0 | 0.99 | 1.858 |
| **ICM** | 6.0 | 1.55 | 1.858 | 0.697 |

Supplementary Table 2: Homogeneous-TE model, human (indices: 0 exterior, 1 blastocoel, 2–19 ICM, 20–166 TE) (Fig. 3e; Extended Data Fig. 7e,h,i).

**Geometrical constraints**

| **Regions** | **Exterior** | **Blastocoel** | **pTE** | **mTE** | **ICM** |
| --- | --- | --- | --- | --- | --- |
| **Exterior** | N/A | 6.0 | 1.0 | 1.0 | 6.0 |
| **Blastocoel** | 6.0 | N/A | 1.0 | 1.0 | 0.9 |
| **pTE** | 1.0 | 1.0 | 0.347 | 0.347 | 0.92 |
| **mTE** | 1.0 | 1.0 | 0.347 | 0.521 | $0.92 \rightarrow 6.0$ |
| **ICM** | 6.0 | 0.9 | 0.92 | $0.92 \rightarrow 6.0$ | 0.39 |

**Sweep: basal mTE**

| **Regions** | **Exterior** | **Blastocoel** | **pTE** | **mTE** | **ICM** |
| --- | --- | --- | --- | --- | --- |
| **Exterior** | N/A | 6.0 | 1.0 | 1.0 | 6.0 |
| **Blastocoel** | 6.0 | N/A | 1.0 | 0.2 .. 1.9 | 0.9 |
| **pTE** | 1.0 | 1.0 | 0.347 | 0.347 .. 1.1 | 0.92 |
| **mTE** | 1.0 | 0.2 .. 1.9 | 0.347 .. 1.1 | 0.521 | 6.0 |
| **ICM** | 6.0 | 0.9 | 0.92 | 6.0 | 0.39 |

**Sweep: apical pTE**

| **Regions** | **Exterior** | **Blastocoel** | **pTE** | **mTE** | **ICM** |
| --- | --- | --- | --- | --- | --- |
| **Exterior** | N/A | 6.0 | 0.25 .. 2.2 | 1.0 | 6.0 |
| **Blastocoel** | 6.0 | N/A | 1.0 | 1.0 | 0.9 |
| **pTE** | 0.25 .. 2.2 | 1.0 | 0.347 | 0.347 .. 1.6 | 0.92 |
| **mTE** | 1.0 | 1.0 | 0.347 .. 1.6 | 0.521 | 6.0 |
| **ICM** | 6.0 | 0.9 | 0.92 | 6.0 | 0.39 |

**Sweep: basal pTE (pTE–blastocoel)**

| **Regions** | **Exterior** | **Blastocoel** | **pTE** | **mTE** | **ICM** |
| --- | --- | --- | --- | --- | --- |
| **Exterior** | N/A | 6.0 | 1.0 | 1.0 | 6.0 |
| **Blastocoel** | 6.0 | N/A | 0.2 .. 1.9 | 1.0 | 0.9 |
| **pTE** | 1.0 | 0.2 .. 1.9 | 0.347 | 0.347 .. 1.1 | 0.92 |
| **mTE** | 1.0 | 1.0 | 0.347 .. 1.1 | 0.521 | 6.0 |
| **ICM** | 6.0 | 0.9 | 0.92 | 6.0 | 0.39 |

Supplementary Table 3: Split model, mouse (14 pTE cells): geometrical constraints and the three separate sweeps (Fig. 3j).

**Geometrical constraints**

| **Regions** | **Exterior** | **Blastocoel** | **pTE** | **mTE** | **ICM** |
|---|---|---|---|---|---|
| **Exterior** | N/A | 6.0 | 3.0 | 3.0 | 6.0 |
| **Blastocoel** | 6.0 | N/A | 1.0 | 1.0 | 1.55 |
| **pTE** | 3.0 | 1.0 | $1.16 \to 0.58$ | 1.16 | 1.858 |
| **mTE** | 3.0 | 1.0 | 1.16 | 1.16 | $1.858 \to 6.0$ |
| **ICM** | 6.0 | 1.55 | 1.858 | $1.858 \to 6.0$ | 0.697 |

**Sweep: basal mTE**

| **Regions** | **Exterior** | **Blastocoel** | **pTE** | **mTE** | **ICM** |
|---|---|---|---|---|---|
| **Exterior** | N/A | 6.0 | 3.0 | 3.0 | 6.0 |
| **Blastocoel** | 6.0 | N/A | 1.0 | 0.2 .. 1.9 | 1.55 |
| **pTE** | 3.0 | 1.0 | 0.58 | 1.16 .. 1.68 | 1.858 |
| **mTE** | 3.0 | 0.2 .. 1.9 | 1.16 .. 1.68 | 1.16 | 6.0 |
| **ICM** | 6.0 | 1.55 | 1.858 | 6.0 | 0.697 |

**Sweep: apical pTE**

| **Regions** | **Exterior** | **Blastocoel** | **pTE** | **mTE** | **ICM** |
|---|---|---|---|---|---|
| **Exterior** | N/A | 6.0 | 0.9 .. 6.1 | 3.0 | 6.0 |
| **Blastocoel** | 6.0 | N/A | 1.0 | 1.0 | 1.55 |
| **pTE** | 0.9 .. 6.1 | 1.0 | 0.58 | 1.16 .. 3.0 | 1.858 |
| **mTE** | 3.0 | 1.0 | 1.16 .. 3.0 | 1.16 | 6.0 |
| **ICM** | 6.0 | 1.55 | 1.858 | 6.0 | 0.697 |

**Sweep: basal pTE (pTE–blastocoel)**

| **Regions** | **Exterior** | **Blastocoel** | **pTE** | **mTE** | **ICM** |
|---|---|---|---|---|---|
| **Exterior** | N/A | 6.0 | 3.0 | 3.0 | 6.0 |
| **Blastocoel** | 6.0 | N/A | 0.2 .. 1.9 | 1.0 | 1.55 |
| **pTE** | 3.0 | 0.2 .. 1.9 | 0.58 | 1.16 | 1.858 |
| **mTE** | 3.0 | 1.0 | 1.16 | 1.16 | 6.0 |
| **ICM** | 6.0 | 1.55 | 1.858 | 6.0 | 0.697 |

Supplementary Table 4: Split model, human (15 pTE cells): geometrical constraints and the three separate sweeps (Fig. 3i; Extended Data Fig. 7j–l). The polar–mural lateral-tension ratio is imposed by lowering the pTE–pTE tension (Supplementary Note, Section 4.2).

**Mouse**

| **Regions** | **Exterior** | **Blastocoel** | **pTE** | **mTE** | **ICM** |
| --- | --- | --- | --- | --- | --- |
| **Exterior** | N/A | 6.0 | 0.8 | 1.0 | 6.0 |
| **Blastocoel** | 6.0 | N/A | 1.0 | 1.0 | 0.9 |
| **pTE** | 0.8 | 1.0 | 0.347 | 0.347 | 0.92 |
| **mTE** | 1.0 | 1.0 | 0.347 | 0.512 | 6.0 |
| **ICM** | 6.0 | 0.9 | 0.92 | 6.0 | 0.433 |

**Human**

| **Regions** | **Exterior** | **Blastocoel** | **pTE** | **mTE** | **ICM** |
| --- | --- | --- | --- | --- | --- |
| **Exterior** | N/A | 6.0 | 3.5 | 3.0 | 6.0 |
| **Blastocoel** | 6.0 | N/A | 1.0 | 1.0 | 1.55 |
| **pTE** | 3.5 | 1.0 | 0.58 | 1.16 | 1.858 |
| **mTE** | 3.0 | 1.0 | 1.16 | 1.16 | 6.0 |
| **ICM** | 6.0 | 1.55 | 1.858 | 6.0 | 0.697 |

Supplementary Table 5: Final (optimal) parameter sets of the split model. Mouse: $\gamma_{\text{pTE-apical}}/\gamma_{\text{mTE-apical}} = 0.8$; human: 1.17. Polar TE morphogenesis (Fig. 4j) is simulated from the human set with $\gamma_{\text{pTE-apical}} = 3.9$ and 4.3 (ratios 1.3 and 1.43).

| **Parameter set** | **ICM–TE** | **ICM–ICM** | **apical TE–TE (pTE–pTE)** | **apical mTE–mTE** |
| --- | --- | --- | --- | --- |
| Mouse, reference embryo | 125.2 | 157.5 | 160.0 | – |
| Mouse, homogeneous optimum | 122.4 | 155.0 | 160.0 | – |
| Mouse, split optimum | 122.4 | 152.2 | 154.9 | 150.3 |
| *Mouse, measured* | $122.2 \pm 21.5$ | $141.1 \pm 22.1$ | $\approx 155$ | – |
| Human, reference embryo | 89.1 | 154.0 | 159.8 | – |
| Human, homogeneous optimum | 89.1 | 154.0 | 161.0 | – |
| Human, split optimum | 89.1 | 154.0 | 170.5 | 157.7 |
| *Human, measured* | $86.8 \pm 20.0$ | $156.8 \pm 17.0$ | $\approx 155$ | – |
| *Human blastoid, measured* | – | $155.1 \pm 15.9$ | – | – |

Angles in degrees, computed from Eqs. S2 and S8 for the parameter sets of Supplementary Tables 1–5. Measured values: mean $\pm$ s.d.; ICM–TE, Fig. 1f; ICM–ICM, Fig. 2b; apical pTE–pTE, Extended Data Fig. 4j.

Supplementary Table 6: Contact angles implied by the parameter sets, and measured values.
